# Cell sorting provides a second layer of quality control during epiblast formation

**DOI:** 10.64898/2026.12.16.774687

**Authors:** Rui Shibata, Masakazu Hashimoto, Dominic K. Devlin, Hiromi Shimojo, Shuji Ishihara, Hiroshi Sasaki

## Abstract

The epiblast is a pluripotent tissue formed in late blastocysts. During its formation, suboptimal cells are competitively eliminated as “losers” via apoptosis to ensure epiblast integrity. Suppression of apoptosis results in blastocysts with a disorganized inner cell mass, in which epiblast and primitive endoderm cells are intermingled with persisting loser cells. However, the fates of these loser cells and their impacts on subsequent development remain unknown. Here we show that when apoptosis is suppressed, persisting loser cells are eliminated from the epiblast through cell sorting during the peri-implantation stage. Mechanistically, this cell sorting is driven by the failure of E-cadherin-mediated cell–cell junctions to mature in loser cells, resulting in weaker cell–cell adhesion and lower cortical tension than in epiblast cells. Thus, mouse embryos employ a two-layered quality control mechanism to ensure the formation of a high-quality epiblast, likely contributing to the robustness of early embryogenesis.

## Introduction

In multicellular organisms, cellular heterogeneity arises within tissues due to fluctuations and stochastic errors.^1–9^ To overcome such heterogeneity, tissues have quality control mechanisms that ensure their integrity. One such mechanism is cell competition, in which cells with relatively low fitness are eliminated from tissues as losers through short-range intercellular communication.^10–13^ Loser cells are characterized by various defects such as metabolic abnormalities, mitochondrial dysfunction, signaling defects, chromosomal abnormalities, reduced protein synthesis, and abnormal cell polarity.^10,14–19^ By eliminating such defective cells, cell competition is thought to contribute to tissue homeostasis and robustness. Indeed, impairment of cell competition mediated by the membrane protein Flower accelerates aging and shortens lifespan in *Drosophila*.^20^

In addition to maintaining adult tissue homeostasis, cell competition also plays critical roles during vertebrate embryogenesis. In zebrafish embryos, cells with aberrant WNT or Sonic hedgehog (Shh) signaling arise during anteroposterior and dorsoventral patterning, respectively, and are competitively eliminated through apoptosis.^21,22^ Inhibition of cell competition disrupts normal pattern formation and subsequent morphogenesis.^21,22^ In mouse embryos, cells with abnormalities in differentiation status, mitochondrial activity, chromosomal ploidy, and other cellular properties arise in the epiblast of early post-implantation embryos at approximately embryonic day (E) 6.0–E6.5 and are eliminated through apoptosis by cell competition.^17,23–26^ Persistence of artificially introduced tetraploid cells following suppression of cell competition causes developmental delay and morphological abnormalities.^25^

Cell competition-mediated quality control also occurs earlier during epiblast formation in blastocyst-stage preimplantation embryos.^27^ In the mouse blastocyst, the inner cell mass (ICM) gives rise to two distinct lineages: the pluripotent epiblast, which generates the entire embryo proper, and the primitive endoderm (PrE), which forms the extraembryonic yolk sac. Although initially specified in a mosaic “salt-and-pepper” distribution within the ICM, epiblast and PrE cells subsequently segregate through cell sorting so that the PrE cells form an epithelial layer facing the blastocoel with the epiblast enclosed between the PrE and polar trophectoderm.^28,29^ During epiblast formation, cells with delayed differentiation, characterized by low activity of the Hippo pathway transcription factor TEAD and low levels of pluripotency factors, arise and are eliminated as losers through apoptosis.^27^ Suppression of apoptosis by caspase inhibitor treatment *in vitro* results in blastocysts in which epiblast and PrE cells are intermingled with persisting loser cells, thus disrupting the segregation of the epiblast and PrE cells.^27^

Mice lacking the pro-apoptotic factors *Bak1* and *Bax* (*Bak1^−/−^;Bax^−/−^*) or *Bak1, Bax* and *Bok* (*Bak1^−/−^;Bax^−/−^;Bok^−/−^*) provide *in vivo* models of impaired apoptosis.^30,31^ Although the majority of these mice exhibit perinatal lethality and abnormalities associated with apoptosis-dependent morphogenesis, such as interdigital webbing and spina bifida,^30,31^ it remains unknown whether these mutants exhibit defects during early embryogenesis and how the persistence of loser cells that are normally eliminated during epiblast formation affects subsequent development. Furthermore, while previous studies have examined the impacts of loser cell persistence on morphogenesis,^21,22,25,27^ the fates of persisting endogenous loser cells have not been investigated. Therefore, a detailed analysis of early embryogenesis in apoptosis-deficient mice is necessary to elucidate both the fates of loser cells generated during epiblast formation and the developmental consequences of their persistence.

Here, we investigated the fates of persisting loser cells generated during epiblast formation in embryos with genetically suppressed apoptosis. While a substantial number of loser cells persisted in preimplantation blastocysts, few were observed in early post-implantation embryos. Live imaging revealed that most loser cells were sorted out of the epiblast during the peri-implantation stage. Mechanistically, reduced E-cadherin-mediated cell–cell adhesion promoted loser cell exclusion through cell sorting. Thus, mouse embryos possess a two-layered quality control mechanism to safeguard the integrity of the epiblast: cell competition first eliminates loser cells via apoptosis, and any cells that escape this process are subsequently excluded from the epiblast through cell sorting at the peri-implantation stage.

## Results

### Disruption of *Bax* suppresses apoptosis and elimination of loser cells during preimplantation development *in vitro*

During epiblast formation, suboptimal cells are eliminated from the epiblast with apoptosis as losers of cell competition.^27^ Pharmacological inhibition of apoptosis in blastocysts suppressed elimination of losers and disrupted organization of ICM, in which epiblast and PrE cells were intermingled with persisting loser cells.^27^ We reasoned that the most effective way to examine the effects of persistence of loser cells on post-implantation development is to genetically suppress apoptosis. Among the pro-apoptotic members of the BCL-2 protein family, *Bax*, *Bak1*, and *Bok*, which redundantly promote intrinsic apoptosis during mouse embryogenesis,^30^ *Bax* was predominantly expressed in ICM and epiblast of pre-implantation embryos^32^ (Figure S1A). Therefore, we generated *Bax* knockout (KO) embryos via CRISPR/Cas9 genome editing of zygotes as described previously.^33^ *Bax* KO embryos exhibited a significantly decreased number of apoptotic cells at the mid-blastocyst stage (Figures 1A and 1B), when cell competition occurs. Apoptosis was also maintained at a low level in *Bax* KO embryos even when apoptosis was induced by treatment with a topoisomerase inhibitor, etoposide^34^ (Figures S1B and S1C), indicating efficient suppression of apoptosis.

**Figure 1.**
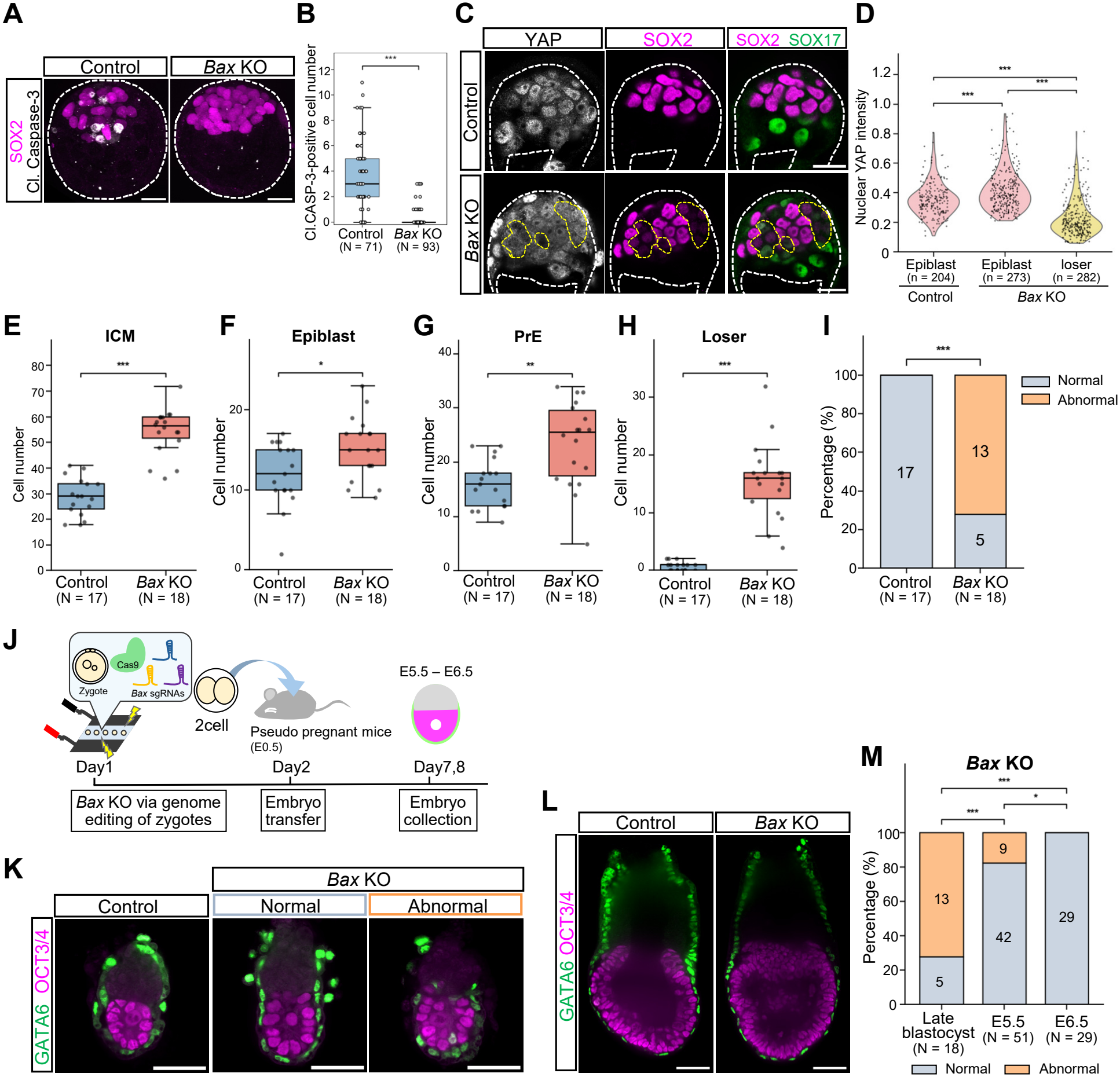
Abnormalities in *Bax* KO embryos are largely resolved by the early post-implantation stage. (A) Representative maximum intensity projection images of control and *Bax* KO embryos at the mid-blastocyst stage, stained for SOX2 (magenta) and cleaved caspase-3 (white). White dashed lines indicate embryo outlines. Scale bars, 20 µm. (B) Quantification of cleaved caspase-3 positive cells in control and *Bax* KO embryos shown in (A). Each dot represents an individual embryo. \*\*\**p* < 0.001 (two-tailed unpaired Welch’s *t*-test). (C) Representative immunofluorescence images of control and *Bax* KO embryos at the late blastocyst stage, stained for YAP (white), SOX2 (magenta), and SOX17 (green). White and yellow dashed lines indicate embryo outlines and loser cells, respectively. Scale bars, 20 µm. (D) Quantification of nuclear YAP intensity in epiblast and loser cells shown in (C). Each dot represents an individual cell. \*\*\**p* < 0.001 (one-way ANOVA followed by Tukey’s multiple-comparison test). (E-H) Quantification of the numbers of total ICM (E), epiblast (F), PrE (G), and Loser (H) cells shown in (C). Each dot represents an individual embryo. \**p* < 0.05, \*\**p* < 0.01, \*\*\**p* < 0.001 (two-tailed unpaired Welch’s *t*-test). (I) Proportion of control and *Bax* KO embryos showing abnormal segregation of epiblast and PrE cells, as shown in (C). Numbers in each segment indicate the number of embryos in each category. *** *p* < 0.001 (Fisher’s exact test). (J) Schematic of the experimental design. (K–L) Representative immunofluorescence images of control and *Bax* KO embryos at the E5.5(K) and E6.5(L), stained for GATA6 (green) and OCT3/4 (magenta). Scale bars, 50 µm. (M) Proportion of *Bax* KO embryos showing abnormal segregation of the epiblast and PrE cells shown in (C), (K), and (L). Numbers in each segment indicate the number of embryos in each category. \**p* < 0.05, \*\*\**p* < 0.001 (Pairwise Fisher’s exact test with Holm correction). See also Figure S1.

At the late blastocyst stage, the ICM of control embryos cultured *in vitro* consists of epiblast and PrE cells expressing high level of SOX2 and SOX17, respectively, and these cells were clearly segregated. In *Bax* KO embryos, the loser cells, characterized by weak nuclear localization of the TEAD coactivator YAP1 and either weak co-expression of SOX2 and SOX17 (SOX2–SOX17-low cells) or weak expression of SOX2, were present (Figures 1C, 1D, and S1D), similar to the embryos in which apoptosis was pharmacologically inhibited.^27^ In addition to the persistence of loser cells, *Bax* KO embryos exhibited increased numbers of ICM, epiblast and PrE cells (Figures 1E–1H). Furthermore, 72% of the *Bax* KO embryos exhibited incomplete segregation of the epiblast and PrE cells (Figure 1I). These results suggest that *Bax* deficiency is sufficient to suppress cell competition-induced apoptosis in preimplantation embryos, leading to the persistence of loser cells and defects in segregation of epiblast and PrE cells.

### Abnormalities in *Bax* KO embryos are largely resolved by the early post-implantation stage

To investigate how the abnormalities observed in preimplantation *Bax* KO embryos affect subsequent development, we analyzed post-implantation embryos (with implantation occurring at E4.5). *Bax* KO embryos were transferred into pseudopregnant females at the 2- or 8-cell stages and collected at embryonic days (E) 5.5 and E6.5 for analysis (Figure 1J). At E5.5, the gross morphology of *Bax* KO embryos was normal and 18% of *Bax* KO embryos exhibited ectopic allocation of only one or two GATA6-positive visceral endoderm (VE) cells, which are derived from the primitive endoderm, within the OCT3/4-positive epiblast cells (Figure 1K). The level and frequency of abnormalities of E5.5 *Bax* KO embryos were significantly lower than those of late blastocyst stage embryos, and these abnormalities were not observed in E6.5 embryos (Figures 1L and 1M). In the epiblast of post-implantation embryos, expression of *Bax* slightly decreased between E5.5 and E6.5, whereas expression of *Bok* gradually increased^35^ (Figure S1E). Consistent with these changes in *Bax* and *Bok1* expression, *Bax* KO embryos did not exhibit apoptosis at E5.5 but did exhibit apoptosis at E6.5 (Figures S1F-S1I). Therefore, the observed strong reduction of abnormality at E5.5 is apoptosis-independent, whereas loss of abnormality at E6.5 may involve an apoptosis-dependent mechanism. Together, these results indicate the abnormalities observed in *Bax* KO preimplantation embryos are mostly corrected by E5.5, which suggests that loser cells were either eliminated via unknown mechanisms or differentiated into the appropriate lineages.

### Loser cells are largely eliminated at the peri-implantation stage

To identify the precise stage at which abnormalities are corrected, we next analyzed *Bax* KO embryos around peri-implantation stage. We classified the developmental stages based on NANOG expression levels, which decline between E4.5 and E4.75 as epiblast pluripotency transitions from naïve to formative^36,37^ (Figures 2A and 2B). At E4.25 preimplantation stage, the ICM of *Bax* KO embryos contained loser cells that disturbed the segregation of epiblast and PrE cells, whereas control embryos exhibited clear segregation of epiblast and PrE cells (Figures 2C, 2G, S2A, and S2B). In addition to the presence of loser cells, the total ICM cell number was significantly higher (Figure 2D). While the number of epiblast cells was comparable (Figure 2E), the number of PrE cells was significantly reduced (Figure 2F). However, at E4.5, the number of loser cells in *Bax* KO embryos had markedly decreased compared to E4.25, and the total ICM cell number as well as the numbers of epiblast and PrE cells were comparable to those in control embryos, indicating substantial elimination of loser cells between E4.25 and E4.5 (Figures 2C–2G and S2A). Moreover, the proportion of embryos where epiblast and PrE cells fail to segregate drops between E4.25 and E4.75 (Figure S2B).

**Figure 2.**
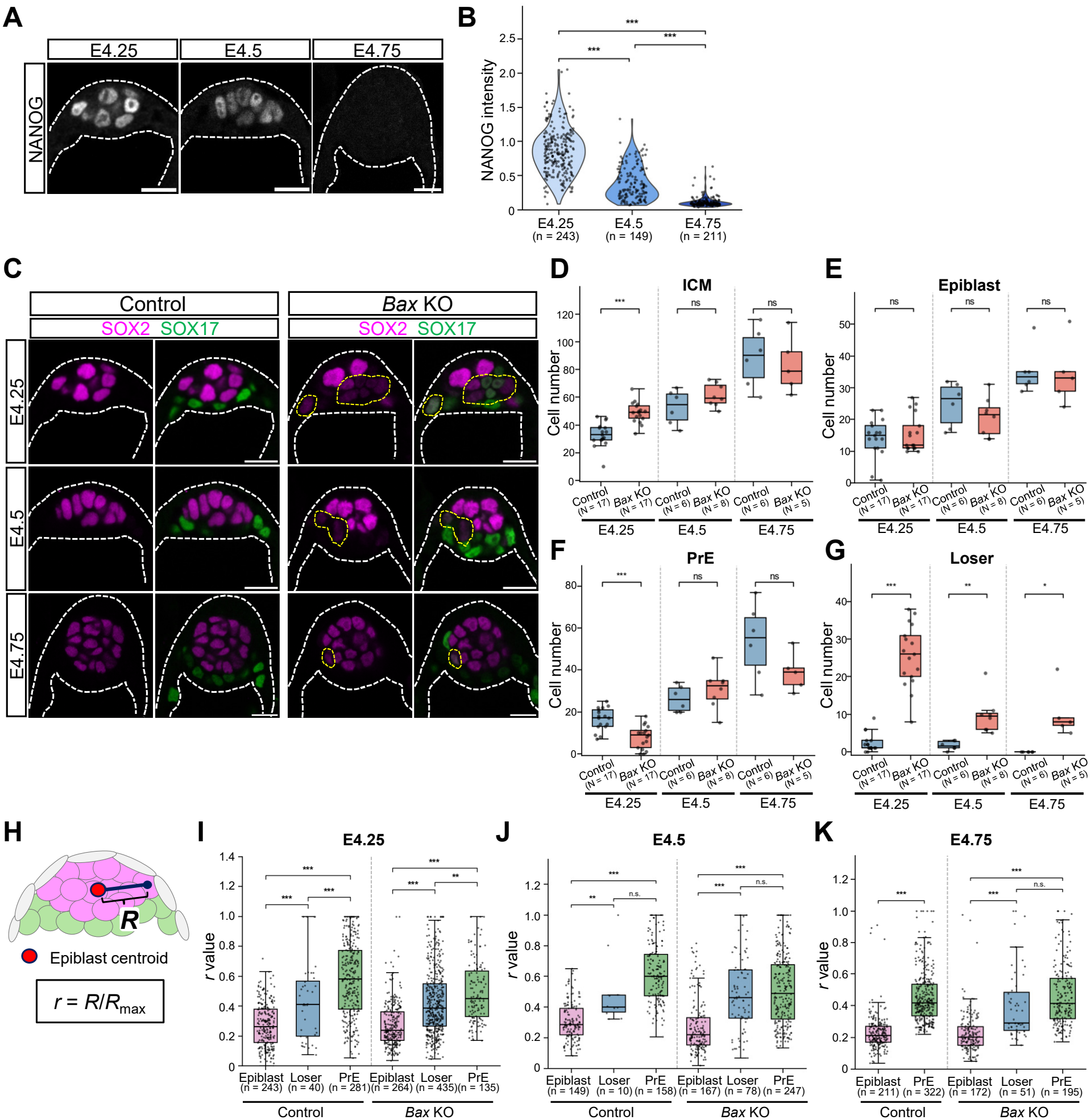
Loser cells are largely eliminated from the epiblast during the peri-implantation stage. (A) Representative images of NANOG expression in control embryos from E4.25 to E4.75. White dashed lines indicate embryo outlines. Scale bars, 20 µm. (B) Quantification of NANOG signal intensities in epiblast cells shown in (A). Each dot represents an individual cell. \*\*\**p* < 0.001 (one-way ANOVA followed by Tukey’s multiple-comparison test). (C) Representative images of control and *Bax* KO embryos at E4.25, E4.5, and E4.75 stained for SOX2 (magenta) and SOX17 (green). White and yellow dashed lines indicate the embryo outlines and loser cells, respectively. Scale bars, 20 µm. (D–G) Quantification of the numbers of total ICM (D), epiblast (E), PrE (F), and loser (G) cells in control and *Bax* KO embryos at E4.25, E4.5, and E4.75. Each dot represents an individual embryo. \**p* < 0.05, \*\**p* < 0.01, \*\*\**p* < 0.001; n.s., not significant (two-tailed unpaired Welch’s *t*-test). (H) Schematic of the method used to calculate *r* values. The *r* value represents the normalized distance from the centroid of the epiblast cell population to the nucleus of each individual cell. (I–K) Quantification of *r* values for epiblast, loser, and PrE cells of control and *Bax* KO embryos at E4.25 (I), E4.5 (J), and E4.75 (K). Each dot represents an individual cell. \*\**p* < 0.01, \*\*\**p* < 0.001; n.s., not significant (one-way ANOVA followed by Tukey’s multiple-comparison test and two-tailed unpaired Welch’s *t-*test). See also Figure S2.

To quantitatively assess the segregation of epiblast and PrE cells, we measured the distance (*R*) from the centroid of the epiblast cell population to the nucleus of each cell (Figure 2H). The relative distance (*r*) was then calculated by normalizing *R* to the maximum *R* value within each ICM, such that the farthest cell had an *r* value of 1. In control embryos, the *r* values of PrE cells were significantly larger than those of epiblast cells, with the difference in the mean *r* value of PrE and epiblast (Δ*r*, Δ*r*[PrE] = *r*[PrE]mean – *r*[epiblast]mean) being 0.33, 0.32, and 0.23 at E4.25, E4.5, and E4.75, respectively (Figures 2I–2K and S2C–S2E). This result indicates that epiblast and PrE cells are already segregated by E4.25 in control embryos. In *Bax* KO embryos, however, the difference in the mean *r* value of PrE and epiblast was lower than control embryos at E4.25 (0.22 vs 0.33) and E.4.5 (0.24 vs 0.32), but similar to control embryos at E4.75 (0.24 vs 0.23) (Figures 2I–2K and S2C–S2E). This result indicates that segregation of epiblast and PrE cells is delayed in *Bax* KO embryos from approximately E4.25 to E4.75. We wondered whether this delayed segregation of epiblast and PrE cells was related to the segregation of loser cells in *Bax* KO embryos by measuring their *r* value. The *r* values of loser cells were higher than those of epiblast cells, but smaller than those of PrE cells at E4.25 (Figure 2I), which indicates that loser cells are intermingled between epiblast and PrE cells. However, there was no difference in *r* values between loser and PrE cells at E4.5 (Figure 2J), indicating that loser cells are also segregated from the epiblast between E4.25 and E4.5. Taken together, these results suggest that abnormalities caused by suppression of apoptosis at E4.25 are largely resolved during the peri-implantation stage accompanied by the elimination of loser cells, a process that may involve their segregation from the epiblast.

### *Yap1*-deficient loser cells are eliminated from the epiblast/ICM via cell sorting

To investigate how loser cells are eliminated from the ICM when apoptosis is suppressed, we established a chimeric embryo system to track *Yap1* KO cells as artificial losers. Cells lacking *Tead1* or its coactivator *Yap1* exhibit reduced TEAD transcription factor activity and are efficiently eliminated as losers due to cell competition during epiblast formation in normal embryos.^27^ We therefore generated chimeric embryos consisting of DsRed-expressing wildtype and *Yap1* KO cells (*DsRed* ⟺ *Yap1* KO), by aggregating four blastomeres each from eight-cell stage *R26-DsRed* and *Yap1* KO embryos generated by genome editing of zygotes^38,39^ (Figure 3A). In the resulting embryos, *Yap1* KO cells were labeled by the absence of DsRed fluorescent signals.

**Figure 3.**
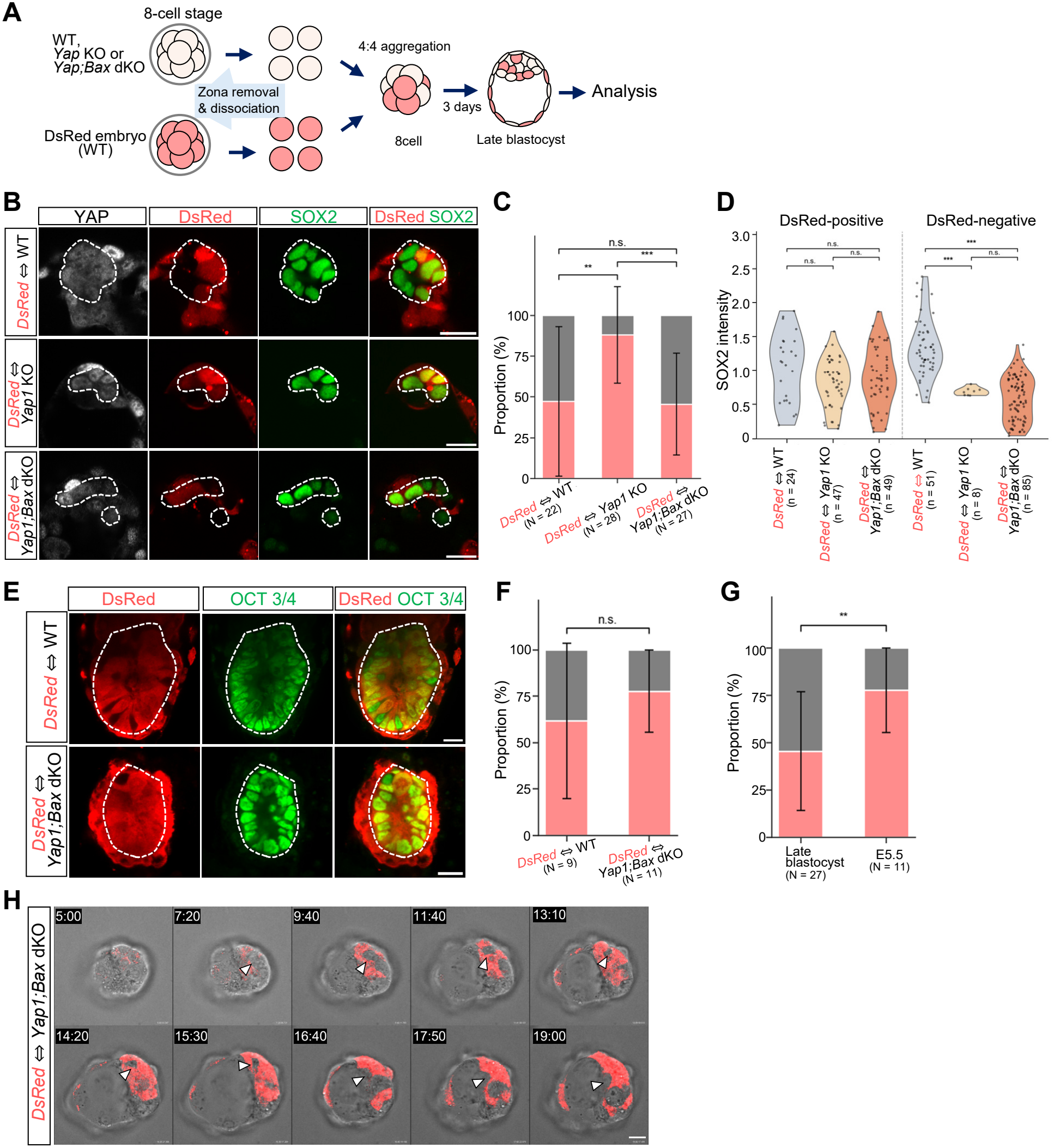
*Yap1*-deficient loser cells are eliminated from the epiblast/ICM via cell sorting. (A) Schematic of the experimental procedures. (B) Representative images of *DsRed* (wildtype) ⟺ wildtype, *DsRed* ⟺ *Yap1* KO, and *DsRed* ⟺ *Yap1;Bax* dKO embryos at the late blastocyst stage stained for YAP (white) and SOX2 (green). White dashed lines indicate the epiblast. Scale bars, 20 µm. (C) Proportion of DsRed-positive cells within the epiblast of *DsRed* ⟺ wildtype, *DsRed* ⟺ *Yap1* KO, and *DsRed* ⟺ *Yap1;Bax* dKO embryos shown in (B). Differences among groups were analyzed by the Kruskal–Wallis test followed by pairwise Mann–Whitney *U* tests with Holm correction. \*\**p <* 0.01, \*\*\**p* < 0.001; n.s., not significant. (D) Quantification of SOX2 signal intensities in DsRed-positive and negative cells in embryos shown in (B). \*\*\**p* < 0.001; n.s., not significant (one-way ANOVA followed by Tukey’s multiple-comparison test). (E) Representative images of DsRed ⟺ wildtype and *DsRed* ⟺ *Yap1;Bax* dKO embryos at E5.5, stained for OCT3/4 (green). White dashed lines delineate the epiblast. Scale bars, 20 µm. (F) Proportions of DsRed-positive cells within the epiblast of DsRed ⟺ wildtype and DsRed ⟺ Yap1*;Bax* dKO embryos at E5.5 shown in (E). n.s., not significant (two-tailed Mann–Whitney *U* test). (G) Proportion of DsRed-positive cells within the epiblast of DsRed ⟺ Yap1*;Bax* dKO embryos at the late blastocyst stage and E5.5. \*\**p* < 0.01 (two-tailed Mann–Whitney *U* test). (H) Representative time-lapse montage of a DsRed ⟺ Yap1*;Bax* dKO embryo. Numbers in each panel indicate the elapsed time (h:min). The arrowhead marks a cell undergoing sorting and elimination toward the blastocoel cavity. Scale bar, 20 µm.

At the late blastocyst stage, while the epiblast of control *DsRed* ⟺ wildtype embryos contained approximately half of DsRed-negative cells, *DsRed* ⟺ *Yap1* KO embryos exhibited a significant reduction of *Yap1* KO cells within the epiblast, reproducing previous results^27^ (Figures 3B and 3C). As expected, simultaneous disruption of *Yap1* and *Bax* (*DsRed* ⟺ *Yap1;Bax* double-KO [dKO] embryos) suppressed the elimination of *Yap1* KO (*Yap1;Bax* dKO) cells (Figures 3B and 3C). Most of the remaining *Yap1;Bax* dKO cells exhibited significantly lower level of SOX2 expression (Figures 3B and 3D), similar to the loser cells observed in *Bax* KO embryos (Figures 1C and S1D). Thus, *DsRed* ⟺ *Yap1* KO embryos recapitulate cell competition in pre-implantation embryos, and *DsRed* ⟺ *Yap1;Bax* dKO embryos enable the visualization of the surviving loser cell population. To examine the fate of apoptosis-suppressed loser cells at the early post-implantation stage, we transferred these chimeric embryos into pseudopregnant females. At E5.5, the proportion of DsRed-negative *Yap1;Bax* dKO cells within the OCT3/4-positive epiblast cells in *DsRed* ⟺ *Yap1;Bax* dKO embryos tended to be lower than that of DsRed-negative cells of control *DsRed* ⟺ wildtype embryos (Figures 3E and 3F), and was significantly lower than that of the late blastocyst (Figure 3G). These results are consistent with the strong reduction in abnormalities observed by E5.5 in *Bax* KO embryos (Figures 1K and 1M), and suggest that, in the absence of apoptosis, loser cells are eliminated from epiblast by E5.5 rather than differentiating into epiblast cells.

Because the number of loser cells is strongly reduced without apoptosis (Figure 2G), we next analyzed behavior of artificial loser cells using time-lapse imaging of *DsRed* ⟺ *Yap1;Bax* dKO embryos. The unlabeled loser cells located inside the ICM gradually moved towards blastocoel and reached the ICM–blastocoel boundary (Figure 3H, Movie S1). These results indicate that, when apoptosis is suppressed, loser cells are eliminated from the ICM during the peri-implantation stage through cell migration rather than cell death or trans-differentiation.

### Endogenous loser cells are eliminated through cell sorting

While chimeric analyses demonstrated that loser cells generated by *Yap1* deficiency are excluded from the ICM, we sought to determine whether endogenous loser cells behave similarly in intact *Bax* KO embryos. To directly track the fates of endogenous loser cells, we aimed to generate a mouse line that specifically labels this population. To this end, we first screened for genes selectively expressed in loser cells in preimplantation embryos by comparing bulk RNA-seq profiles of ICMs isolated from control and Z-VAD-FMK-treated late blastocysts (Figure S3A). We identified 20 candidate genes that were highly expressed in Z-VAD-FMK-treated ICMs but minimally expressed in control ICMs (Table S1). We then narrowed down this list to genes that were also selectively expressed in loser cells of E5.5 post-implantation embryos^26^ (Figures 4A, S3B, and S3C; Table S2) and exhibited low expression levels in the ICMs of normal E3.5 and E4.5 blastocysts^32^ (Figure S3D). This filtering process yielded five genes (*Plk2*, *Ddit4l*, *Hspa1a*, *Tppp3*, and *Cd24a*), among which *Plk2* exhibited the highest expression in Z-VAD-FMK-treated ICMs and the greatest upregulation in post-implantation loser cells (Tables S1 and S2). We further confirmed the selective expression of *Plk2* in loser cells by performing hybridization chain reaction RNA fluorescence *in situ* hybridization (HCR RNA-FISH) on Z-VAD-FMK-treated late blastocysts (Figure 4B). Based on these findings, we selected *Plk2* as a marker for labeling endogenous loser cells.

**Figure 4.**
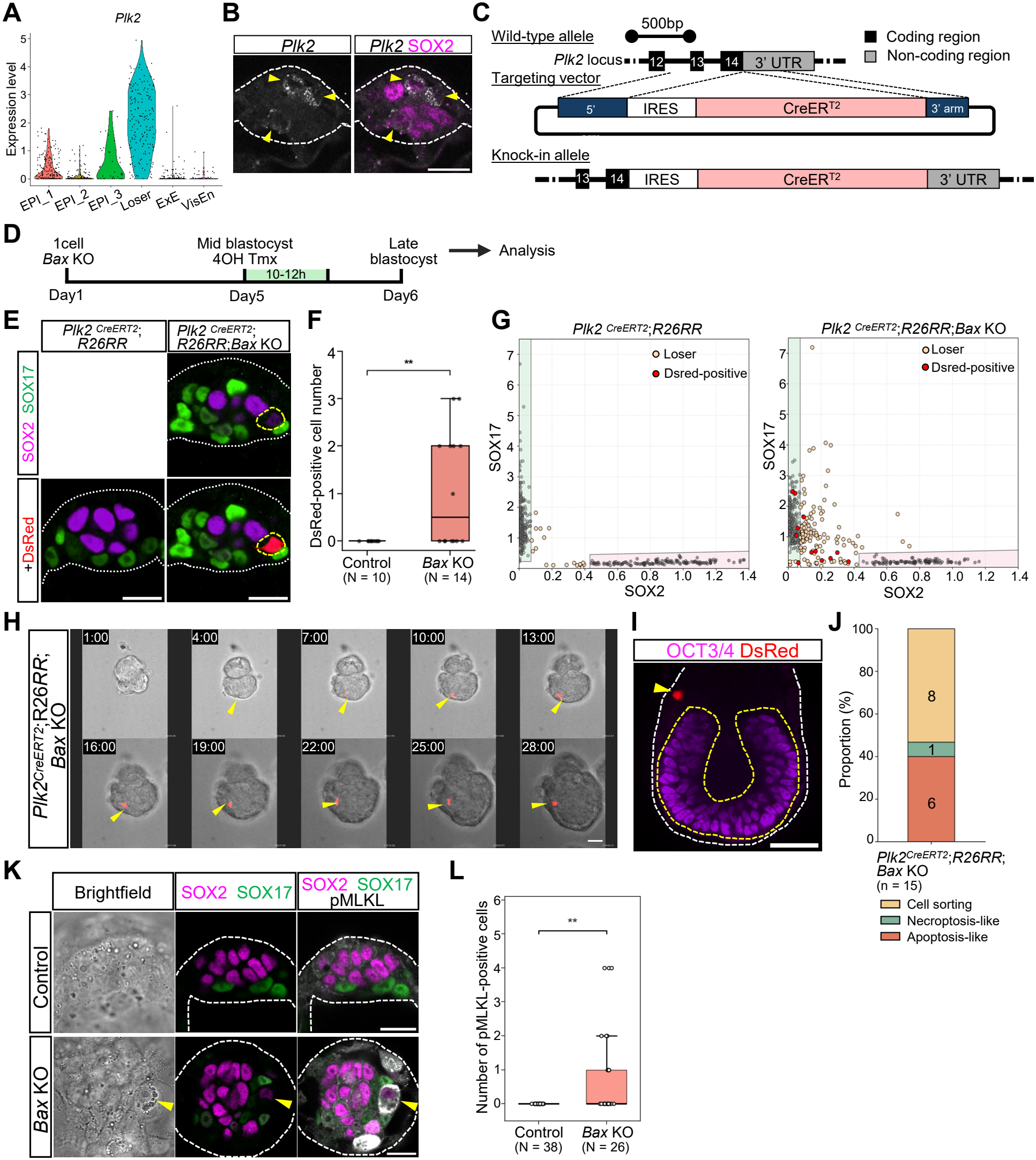
Endogenous loser cells are eliminated from epiblast via migration. (A) Violin plots of *Plk2* expression levels in E5.5 embryos cultured for 16 h with or without a caspase inhibitor, Z-VAD-FMK.^26^ EPI_1/EPI_2 and EPI_3 correspond to the normal (winner) epiblast and intermediate states, respectively. ExE, extraembryonic ectoderm; VisEn, visceral endoderm. (B) Representative image of Z-VAD-FMK-treated late blastocyst stained for *Plk2* RNA (white) and SOX2 (magenta). Yellow arrowheads indicate loser cells. Scale bar, 20 µm. (C) Schematic of the knock-in strategy for the *Plk2* allele. Black and gray boxes indicate coding and non-cording regions, respectively. Numbers in the black boxes indicate exon numbers. (D) Schematic of the experimental timeline. (E) Representative images of *Plk2^CreERT2^;R26RR* and *Plk2^CreERT2^;R26RR*;*Bax* KO embryos at the late blastocyst stage. White and yellow dashed lines indicate the embryo outlines and loser cells, respectively. Scale bars, 20µm. (F) Quantification of the number of DsRed-positive cells in *Plk2^CreERT2^;R26RR* and *Plk2^CreERT2^;R26RR;Bax KO* embryos. Each dot represents an individual embryo. (G) Quantification of SOX2 and SOX17 signal intensities in *Plk2^CreERT2^;R26RR* (left) and *Plk2^CreERT2^;R26RR;Bax* KO (right) embryos. Each dot represents an individual cell, with red dots indicate DsRed-positive cells. (H) Time-lapse montage of a *Plk2^CreERT2^;R26RR;Bax* KO embryo transitioning from the late blastocyst stage to the egg cylinder stage. Numbers in each panel indicate elapsed time (h:min). Yellow arrowheads indicate a DsRed-positive cell. Scale bar, 30 µm. (I) Immunofluorescence image of the embryo tracked in (H) stained for OCT3/4. White and yellow dashed lines indicate embryo outlines and epiblast, respectively. Scale bar, 50 µm. (J) Proportion of cell fate among DsRed-positive cells in *Plk2^CreERT2^;R26RR;Bax* KO embryos determined by timelapse-imaging. Numbers within each segment indicate the number of embryos in the corresponding category. (K) Representative images of control and *Bax* KO embryos at the late blastocyst stage, stained for pMLKL (white), SOX2 (magenta), and SOX17 (green). Yellow arrowheads indicate pMLKL-positive cells. White dashed lines indicate the embryo outlines. Scale bars, 20 µm. (L) Quantification of the number of pMLKL-positive cells in control and *Bax* KO embryos shown in (K). Each dot represents an individual embryo. \*\**p* < 0.01 (two-tailed unpaired Welch’s *t*-test). See also Figure S3.

We then generated a *Plk2^CreERT2^* mouse line, in which *IRES*-*CreER^T2^* was knocked in downstream of the *Plk2* coding sequence (Figure 4C). By crossing with a Cre reporter mouse line, *R26RR*, we established *Plk2^CreERT2^;R26RR* mice, in which the progeny of *Plk2*-expressing cells are labelled with DsRed expression after treatment with 4-hydroxytamoxifen (4-OHT). To validate whether the *Plk2^CreERT2^;R26RR* embryos label loser cells, we disrupted *Bax* in *Plk2^CreERT2^;R26RR* zygotes with genome editing and cultured *in vitro*. These embryos were cultured in a medium containing 4-OHT from the mid blastocyst stage for 10–12 hours and subsequently cultured without 4-OHT (Figure 4D). At the late blastocyst stage, *Plk2^CreERT2^;R26RR;Bax* KO embryos exhibited DsRed expression in a few ICM cells (Figures 4E and 4F). DsRed-positive cells exhibited low SOX2 expression, a hallmark of loser cells, whereas a subset of these cells displayed PrE features (Figures 4E and 4G), indicating that DsRed labels a fraction of loser cells as well as a small fraction of PrE cells.

To follow the fates of remaining loser cells into post-implantation development, we performed time-lapse imaging of *Plk2*^CreERT2^*;R26RR;Bax* KO embryos using 3D-gel embedded embryo culture (3D-geec)^40^ from the peri-implantation blastocyst to post-implantation stages for approximately 48 hours as described previously.^33^ Because DsRed-positive cells contain a small fraction of PrE cells, we restricted our analysis to DsRed-positive cells that were initially located within or the edge of the epiblast and were subsequently eliminated from the epiblast during imaging. These cells were eliminated through three distinct patterns: (1) cell sorting out of the epiblast during epiblast elongation (8/15, Figures 4H-4J, migration to ExE, Movie S2), (2) necroptosis-like cell death (1/15, Figure 4J), and (3) apoptosis-like cell death (6/15, Figure 4J). Consistent with the observed morphological changes characteristic of necroptosis-like cell death (cell swelling followed by plasma membrane rupture), phosphorylated MLKL (pMLKL), a marker of necroptosis,^41^ was detected in a subset of *Bax KO* loser cells (Figures 4K and 4L). Apoptosis-like cell death occurred because *Bax* KO did not suppress apoptosis at E6.5 (Figures S1H and S1I).

Together, these results suggest that elimination of endogenous loser cells from epiblast between peri- to early post-implantation stage embryos also occurs via migration.

### Reduction in E-cadherin mediated cell adhesion is a candidate mechanism of loser cell elimination

Our immunofluorescence staining and time-lapse imaging analyses suggest that persisting loser cells in *Bax* KO embryos are eliminated from the ICM through cell migration during the peri-implantation stage. One candidate mechanism driving this migration is cell sorting based on differences in cell–cell adhesion between loser cells and epiblast cells. To test this possibility, we focused on the major cell adhesion molecule in the ICM and epiblast, E-cadherin^42^ (Figures S4A and S4B), and examined its subcellular distribution during epiblast formation. At the early blastocyst stage, E-cadherin exhibited a diffuse or mesh-like distribution along cell surface, whereas at the mid and late-stages it exhibited a dot-like distribution (Figures 5A–5C), indicating a progression towards E-cadherin clustering. E-cadherin clustering is a hallmark of mature cell-cell adhesion and stabilizes cell–cell adhesion by increasing binding avidity.^43–45^

**Figure 5.**
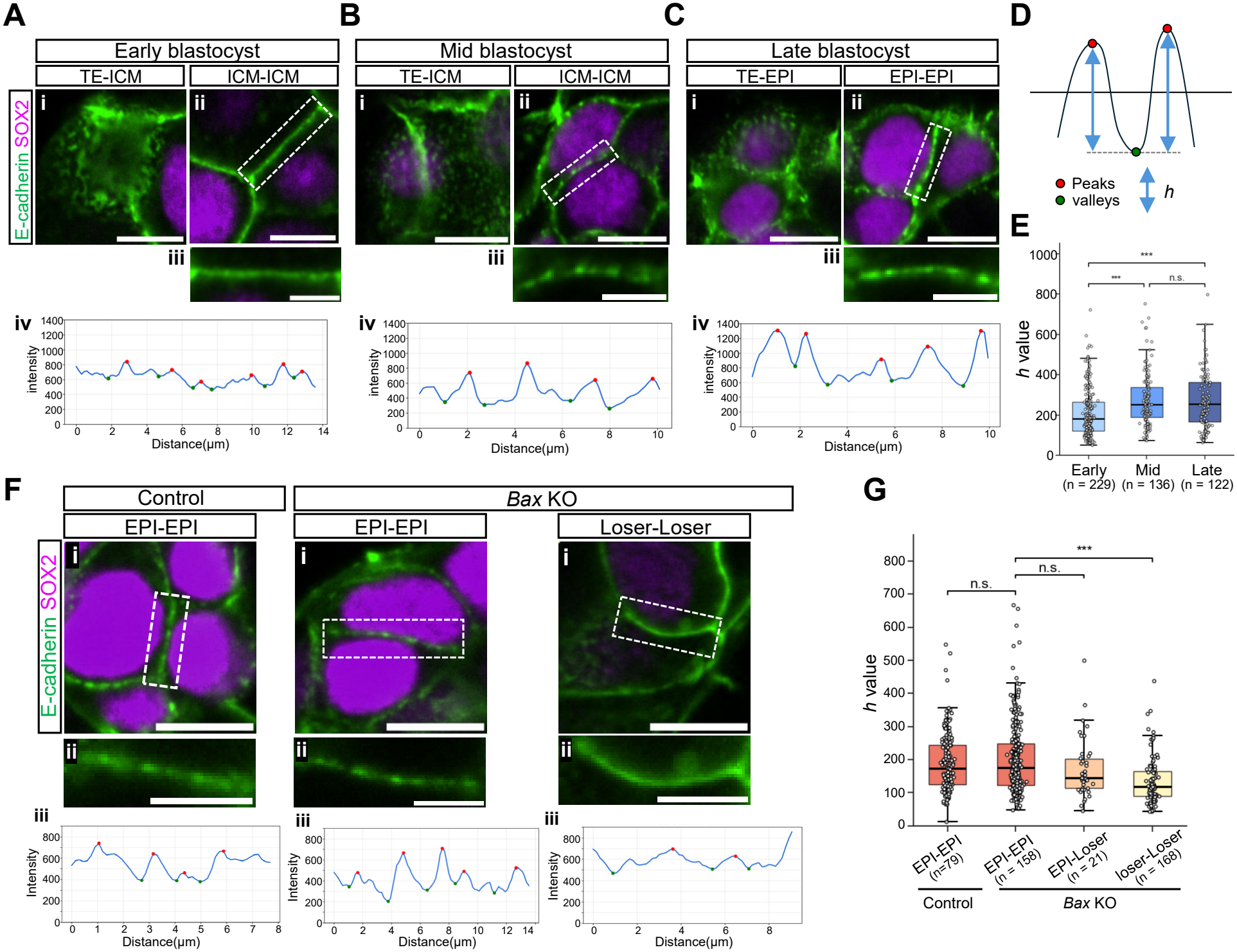
Reduced E-cadherin clustering in loser cells. (A-C) Representative images showing E-cadherin distribution at ICM or epiblast cell–cell junctions at the early (A), mid (B), and late (C) blastocyst stages. Embryos were stained for E-cadherin (green) and SOX2 (magenta). (i, ii) Single z-planes showing the interfaces of TE–ICM (i) and ICM–ICM (ii) interfaces. Scale bars, 10 µm. (iii) Enlarged image of the regions indicated by the white dashed lines in (ii). Scale bars, 5 µm. (iv) Quantification of E-cadherin fluorescence intensity profiles along the cell membranes shown in (iii). (D) Schematic illustrating the method used to quantify E-cadherin fluorescence intensity peak heights (*h* values). (E) Quantification of *h* values of ICM–ICM or epiblast–epiblast junctions at the early, mid, and late blastocyst stages. Each dot represents an individual fluorescence intensity peak. \*\*\**p* < 0.001; n.s., not significant (two-tailed Welch’s *t*-tests with Holm correction). (F) (i) Representative images of control and *Bax* KO embryos at the late blastocyst stage stained for E-cadherin (green) and SOX2 (magenta). Scale bars, 10 µm. (ii) Enlarged images of the junctions indicated by the dashed lines in (i). Scale bars, 5 µm. (iii) Quantification of E-cadherin fluorescence intensity profiles along the cell membranes shown in (ii). (G) Quantification of *h* values in the epiblast of control and *Bax* KO embryos. Each dot represents an individual fluorescence intensity peak. \*\*\**p* < 0.001; n.s., not significant (two-tailed Welch’s *t*-tests with Holm correction). See also Figure S4.

To quantitatively analyze the degree of E-cadherin clustering, we measured immunofluorescence intensity profiles along cell–cell junctions. Because clustering generates discontinuous signal peaks along junctions, and therefore, the height of each peak (which we termed the *h* value, defined as the intensity difference between valley and peak) was measured as a proxy for the degree of clustering (Figure 5D). In epiblast cells, consistent with the observed cluster formation (Figures 5A–5C), *h* values increased from the early to mid-blastocyst stage and remaining high at the late blastocyst stage (Figure 5E). Increase in junctional E-cadherin signal intensity from the early to mid-blastocyst stage (Figure S4C) further indicates that strong E-cadherin-mediated cell–cell adhesion is established during this period. In *Bax* KO embryos at the late blastocyst stage, however, E-cadherin clustering was not evident at the junction of loser–loser cells (Figure 5F), and the *h* values along loser–loser junctions were significantly lower than those of epiblast–epiblast junctions (Figure 5G). In summary, while E-cadherin clustering (i.e. stabilization of E-cadherin-mediated cell–cell adhesion) normally occurs between early and mid-blastocyst stages, persisting loser cells in *Bax* KO embryos fail to form such clusters. These results suggest that the strength of E-cadherin-mediated cell–cell adhesion is weaker in loser cells than in epiblast cells, supporting differential cell-cell adhesion as a plausible mechanism for elimination of loser cells via cell sorting.

### Reduced E-cadherin-mediated cell–cell adhesion promotes cell sorting

To test whether E-cadherin-mediated cell–cell adhesion drives cell sorting in embryos, we first established *TetON-EcadΔECD* mouse line that co-expresses a dominant negative form of E-cadherin lacking extracellular domain (EcadΔECD)^46^ and EGFP upon treatment with doxycycline (Dox) using a Tet-ON system (Figure 6A). Compared with control embryos, *TetON-EcadΔECD* embryos cultured in Dox-containing medium from the early to late-blastocyst stages exhibited robust EGFP expression, increased E-cadherin expression as detected by an antibody against its intracellular domain (anti-EcadICD antibody; Figure S5A), and increased levels of junctional β-catenin complexed with E-cadherin ICD (Figures S5B and S5C). Conversely, immunostaining with an antibody against the extra-cellular domain (anti-EcadECD antibody) revealed weaker signals than in control embryos (Figures 6B and 6C), confirming overexpression of EcadΔECD and indicating that it reduces expression of endogenous E-cadherin. Notably, EcadΔECD-expressing embryos also displayed reduced clustering of endogenous E-cadherin (detected by anti-EcadECD), as shown by significantly lower *h* values (Figures 6B and 6D). Furthermore, EcadΔECD-expressing embryos exhibited lower *h* values for junctional β-catenin signals, indicating that EcadΔECD itself fails to cluster (Figures S5B and S5D). Together, the decreased levels and impaired clustering of endogenous E-cadherin indicate that E-cadherin-mediated cell–cell adhesion is weakened in EcadΔECD-expressing cells.

**Figure 6.**
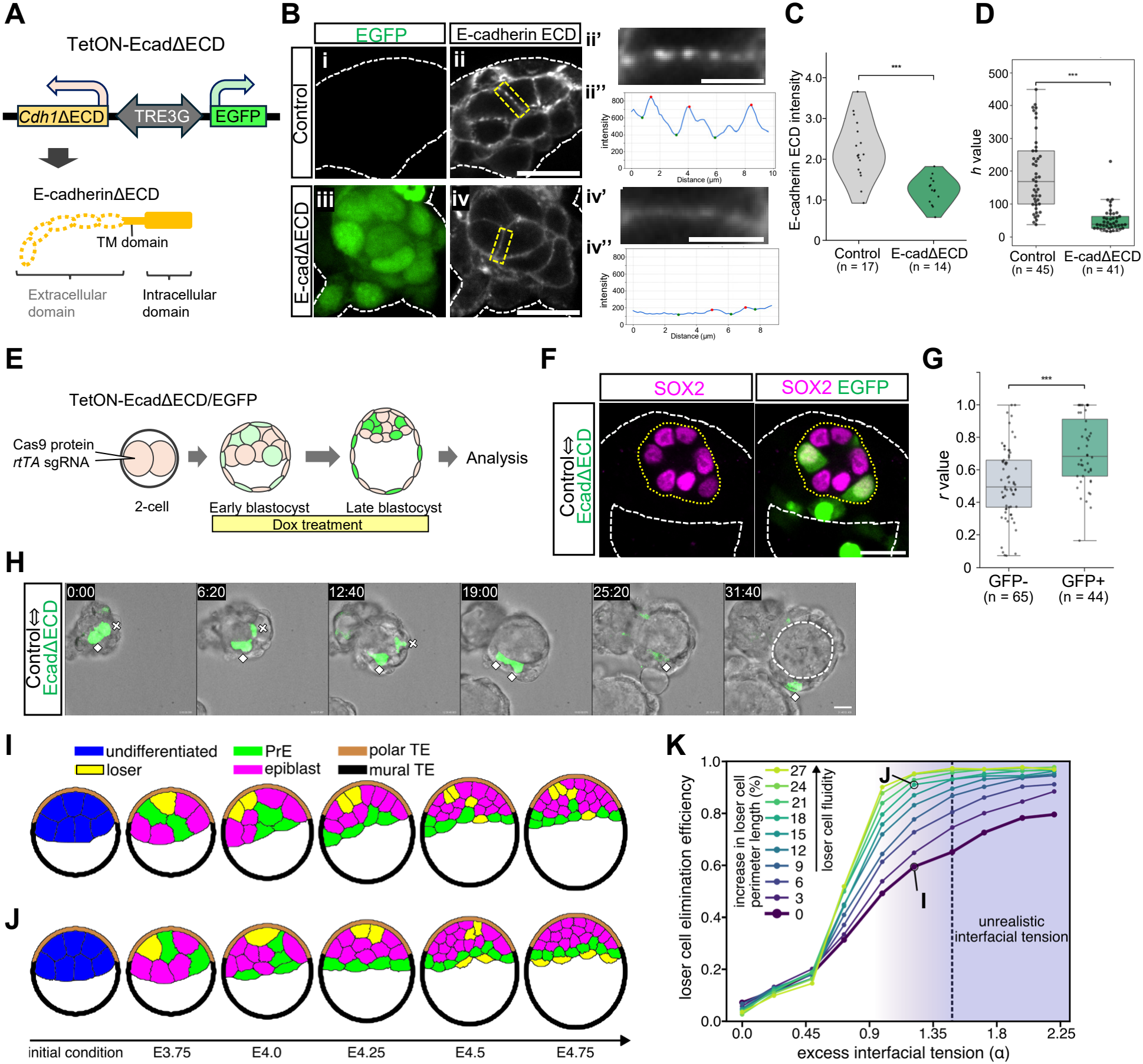
**Reduced E-cadherin-mediated cell–cell adhesion promotes cell sorting**(A) Schematic of the experimental design. (B) Representative images of control and E-cadΔECD embryos at the late blastocyst stage, stained for the extracellular domain (ECD) of E-cadherin (ii, iv). Scale bars, 20 µm. (ii’, iv’) Enlarged images of the junctions indicated by yellow dashed lines of control (ii) and E-cadΔECD (iv) embryos. Scale bars, 5µm. (ii’’, iv’’) Representative fluorescence intensity profiles of the E-cadherin ECD along the cell membranes in control (ii’) and E-cadΔECD (iv’) embryos. (C) Quantification of E-cadherin ECD fluorescence intensity at the cell membranes shown in (B-ii, iv). Each dot represents an individual cell-cell junction. \*\*\**p* < 0.001 (two-tailed unpaired Welch’s *t*-test). (D) Quantification of *h* values obtained from the fluorescence intensity profiles shown in (B-ii’’) and (B-iv’’). Each dot represents an individual fluorescence intensity peak. \*\*\**p* < 0.001 (two-tailed unpaired Welch’s *t*-test). (E) Schematic of the experiments. (F) Representative images of control ⟺ E-cadΔECD embryos at the late blastocyst stage, stained for SOX2 (magenta). White and yellow dashed lines indicate embryo outlines and the epiblast, respectively. Scale bar, 20 µm. (G) Quantification of *r* values in control ⟺ E-cadΔECD embryos, using the centroid of the EGFP-negative cell population as the reference point. \*\*\**p* < 0.001 (two-tailed unpaired Welch’s *t*-test). (H) Time-lapse montage of control ⟺ E-cadΔECD mosaic embryo transitioning from the late blastocyst stage to the egg cylinder stage. Identical symbols represent the same cells throughout time-lapse imaging. Numbers in each panel indicate the elapsed time (h:min). Scale bar, 20 µm. (I, J) Time series of computational *Bax* KO embryo simulations from the initial condition through E3.75–E4.75 (0.25-day intervals). (I) Partial elimination of loser cells (1 in 4) by E4.75. In this simulation, the loser-epiblast interfacial tension is 0.25 and epiblast cell perimeter lengths (fluidity) are equal. (J) Increasing loser cell fluidity (18% perimeter length increase) drives elimination of all 4 loser cells for the same loser-epiblast interfacial tension. (K) Combined high loser-epiblast interfacial tension and increased loser cell perimeter length drive efficient elimination of loser cells in the computational model. Increasing the loser cell perimeter length increases their fluidity. The data where loser and epiblast cell perimeter length are equal is highlighted in bold. The dashed vertical line is the boundary at which loser-epiblast interfacial tension becomes unrealistic. Each data point is an average of 1,000 replicate simulations. The x-axis is the excess loser-epiblast tension relative to epiblast-PrE tension (see Text S1 for full definition). See also Figure S5.

Using this mouse line, we next generated mosaic embryos that express EcadΔECD in half of the embryonic cells by injecting the CRISPR/Cas9 system targeting *rtTA* into one blastomere of the two-cell-stage *TetON-EcadΔECD* embryos (Figure 6E). Upon Dox treatment from the early blastocyst stage, the resulting embryos consisted of GFP-negative control cells and GFP-positive EcadΔECD-expressing cells (control ⟺ *EcadΔECD* embryos). In control ⟺ *EcadΔECD* late blastocysts, among the SOX2-expressing epiblast cells, the distances (*r* values) of GFP-positive epiblast cells from the centroid of GFP-negative epiblast cells were significantly larger than those of GFP-negative cells (Figures 6G and 6G), indicating segregation of the control and *EcadΔECD* epiblast cell populations. Time-lapse imaging of control ⟺ *EcadΔECD* embryos from the peri-implantation stage in 3D-geec revealed that EcadΔECD-expressing cells were sorted out from the epiblast and subsequently disappeared, likely through apoptosis (Figure 6H, Movie S3). Together, these results demonstrate that reducing E-cadherin-mediated cell–cell adhesion triggers cell sorting from the epiblast.

### Differential cell–cell adhesion and increased cell fluidity cooperate to drive loser cell elimination in a Cellular Potts Model

In sorting tissues, differences in E-cadherin-mediated cell–cell adhesion manifest primarily as distinct interfacial tensions between different cell types.^47^ To test whether differential interfacial tension alone is sufficient to drive the elimination of persisting loser cells, we performed computational simulations of *Bax* KO embryos using a hybrid Cellular Potts Model (CPM) from E3.75 to E4.75^48^ (see Text S1 for details). The model represents an ICM composed of proliferating epiblast, PrE, and loser cells, bounded by the blastocoel (modeled as extracellular medium) and the trophectoderm (modeled as a static disc for simplicity). This framework captures both the initial segregation of PrE and epiblast lineages and the subsequent sorting of loser cells. Simulation time was mapped to embryonic time by matching the duration of simulated epiblast–PrE segregation to the experimental E3.75–E4.25 window. To benchmark cells in our simulations with real data, we calibrated the cell fluidity and interfacial tensions of epiblast and PrE cells using previously published measurements from the mouse ICM.^49^ Cell fluidity governs how readily cells migrate and exchange neighbors within a tissue, and is directly linked to cell deformability.^49^ We performed simulations by varying the excess loser-epiblast tension relative to PrE-epiblast tension, denoted α, since interfacial tension between loser cells and epiblast/PrE has not been directly measured. When α = 0, loser cells and epiblast cells exhibit the same adhesion to all cells. As α increases, the adhesion of epiblast cells becomes relatively stronger than loser cells. For each value of α, we ran 1,000 replicate simulations with randomized initial cell positions and stochastic cell-surface fluctuations and assessed whether loser cells achieved efficient elimination (defined as > 80% exclusion from the ICM by E4.75). Our results show that reaching efficient elimination within this developmental window required unrealistically high values of α (Figures 6I and 6K, Movie S4), far above the interfacial tension ratios measured in mouse ICM cells and other embryonic tissues undergoing cell sorting^49,50^ (See Text S1 for details). Thus, our results suggest that differential interfacial tension alone leads to only partial elimination of loser cells via sorting in *Bax* KO embryos.

We therefore asked whether complementary mechanical properties act alongside interfacial tension to promote efficient elimination of loser cells in our CPM. Two plausible candidates implicated in embryonic cell sorting are increased cell fluidity and active cell motility. Increased cell fluidity could arise in loser cells from reduced cortical tension or pulsatile actomyosin contractility.^49,51^ By contrast, increased active motility propels cells forward, and could occur in loser cells via polarized actomyosin contractility.^52^ To evaluate the contributions, we independently varied either loser cell fluidity, which is controlled by increasing the perimeter length of loser cells, or loser cell motility in combination. We found that increasing loser cell fluidity enabled efficient loser cell elimination at realistic values of α (Figures 6J and 6K, Movie S5). In contrast, increasing loser cell motility yielded only a modest improvement in elimination efficiency (Figures S5E and S5F), suggesting that cell motility may not play an essential role in loser cell elimination. One possible explanation is that the ICM contains too few cells to sustain the collective streaming that drives segregation in larger cell ensembles.^53^ Together, our simulations suggest differential cell–cell adhesion works synergistically with increased cell fluidity to achieve efficient loser cell elimination.

### Reduced E-cadherin-mediated cell-cell adhesion induces a mechano-OFF state that may aid cell sorting

Our computational simulations suggested that increased cell fluidity also contributes to loser cell elimination. Because reduced cortical tension can increase cell fluidity, we next asked whether loser cells exhibit reduced mechanical activation of the cell cortex compared with epiblast cells in *Bax* KO embryos. In cultured cells, mechanical activation (mechano-ON) and inactivation (mechano-OFF) produce distinct microtubule and AMOT signatures.^54^ In mechano-ON cells, γ-tubulin-positive centrosomes serve as microtubule organizing centers (MTOCs), that nucleate radial microtubule arrays, promoting AMOT transportation to the pericentrosomal proteasome for degradation.^54^ In mechano-OFF cells, by contrast, centrosome MTOCs are lost, microtubules generate a cage-like structure beneath the cell cortex, and AMOT proteins are stabilized.^54^

At the late blastocyst stage, epiblast cells of control embryos lacked AMOT proteins,^27,55^ contained one or two γ-tubulin foci (centrosomes), and displayed weak α-tubulin (microtubule) signals in the cell cortex and cytoplasm (Figures 7A–7E). Conversely, loser cells in *Bax* KO embryos accumulated AMOT proteins at junctions and in the cytoplasm, had fewer γ-tubulin foci, and in some cells showed strong α-tubulin (microtubule) signals in the cell cortex and cytoplasm (Figures 7A–7E). Unlike epiblast cells, loser cells exhibited cytoplasmic YAP (Figures 1C and 1D) as described previously.^27^ These features show that epiblast cells exhibit characteristics of the mechano-ON cell state, whereas of loser cells exhibit characteristics of the mechano-OFF cell state. Notably, some *EcadΔECD* cells also exhibited features associated with the mechano-OFF cell state, including AMOT expression, reduction of γ-tubulin foci, and strong α-tubulin (microtubule) signals (Figures 7F–7J). Taken together, these results suggest that loser cells are in a state of low mechanical activation, driven in part by weakened E-cadherin-mediated cell-cell adhesion. Low mechanical activation is associated with reduced cortical tension, which may facilitate cell shape changes and corresponds to higher cell fluidity in our computational model. Thus, our results are consistent with the hypothesis that weakened E-cadherin-mediated adhesion in loser cells both alters intercellular interfacial tension and induces a mechano-OFF state, which both work together to drive loser cell elimination via cell sorting.

**Figure 7.**
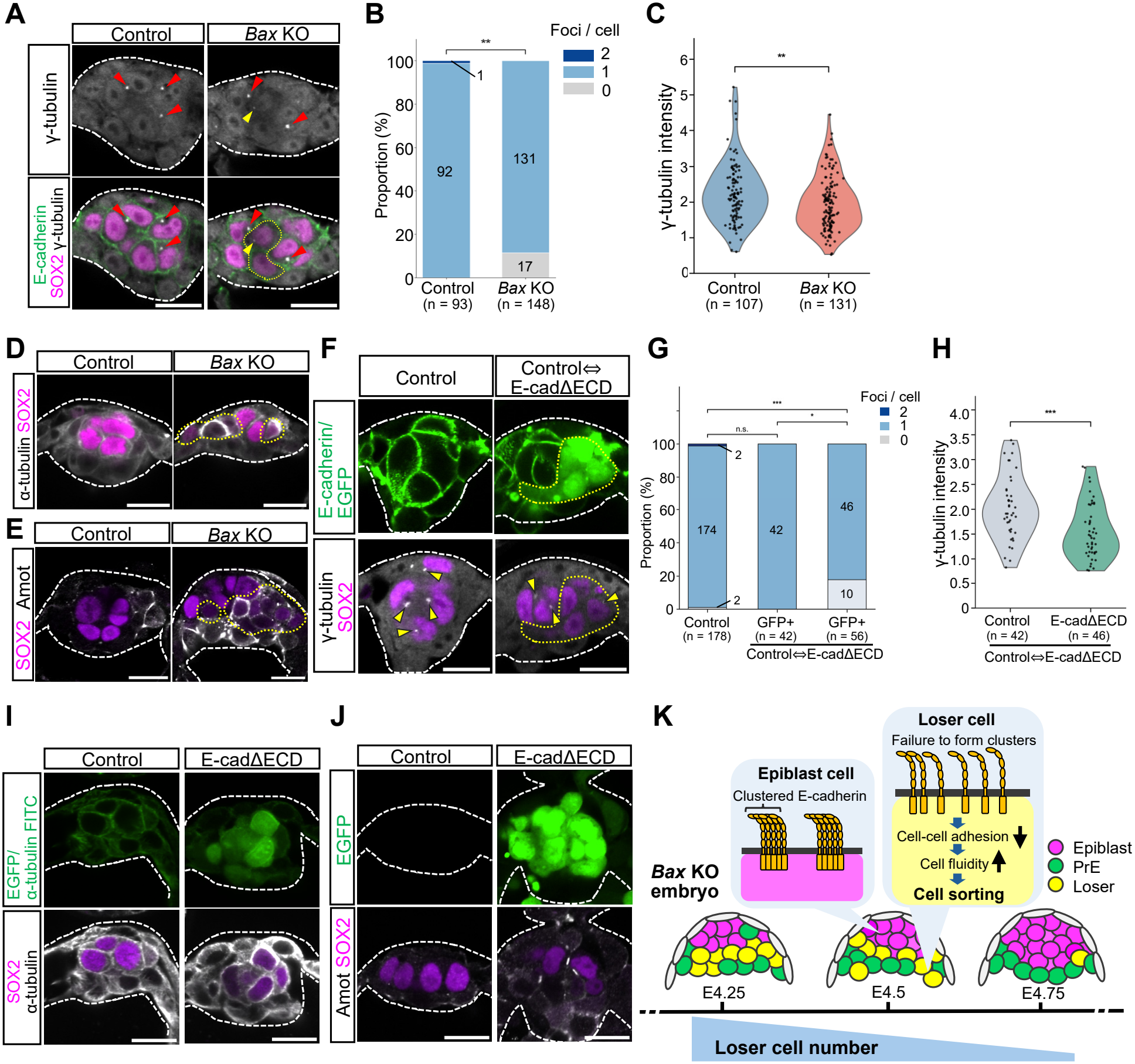
Reduced E-cadherin-mediated cell-cell adhesion induces a mechano-OFF state. (A) Representative images of control and *Bax* KO embryos at the late blastocyst stage, stained for SOX2 (magenta), E-cadherin (green), and γ-tubulin (white). White and yellow dashed lines indicate embryo outlines and loser cells, respectively. Red and yellow arrowheads indicate γ-tubulin foci in epiblast and loser cells, respectively. Scale bars, 20 µm. (B) Proportion of cells categorized according to the number of γ-tubulin foci per cell in control and *Bax* KO embryos. Numbers within each segment indicate the number of cells in the corresponding category. \*\**p* < 0.01 (chi-square test). (C) Quantification of γ-tubulin fluorescence intensity in control and *Bax* KO embryos shown in (A). Each dot represents an individual cell. ** *p* < 0.01 (two-tailed unpaired Welch’s *t*-test). (D, E) Representative images of control and *Bax* KO embryos at the late blastocyst stage, stained for SOX2 (magenta) and α-tubulin (white; D) or Amot (white; E). White and yellow dashed lines indicate the embryo outlines and loser cells, respectively. Scale bars, 20 µm. (F) Representative images of control and control ⟺E-cadΔECD embryos at the late blastocyst stage, stained for E-cadherin (green), SOX2 (magenta), and γ-tubulin (white). White and yellow dashed lines indicate the embryo outlines and E-cadΔECD cells, respectively. Arrowheads indicate γ-tubulin foci in epiblast. Scale bars, 20 µm. (G) Proportion of cells categorized according to the number of γ-tubulin foci per cell in control and control⟺E-cadΔECD embryos. Numbers within each segment indicate the number of cells in the corresponding category. \**p* < 0.05, \*\*\**p* < 0.001; n.s., not significant (pairwise chi-square test with Holm correction). (H) Quantification of γ-tubulin fluorescence intensity in control⟺E-cadΔECD embryos shown in (F). Each dot represents an individual cell. \*\*\**p* < 0.001 (two-tailed unpaired Welch’s *t*-test). (I, J) Representative images of control and E-cadΔECD embryos at the late blastocyst stage, stained for SOX2 (magenta) and α-tubulin (white; I) or Amot (white; J). Dashed lines indicate the embryo outlines. Scale bars, 20 µm. (K) Model of loser cell elimination in embryos with suppresssed apoptosis.

## Discussion

In preimplantation mouse embryos, unfit cells arising during epiblast formation are eliminated from the epiblast through apoptosis as a consequence of cell competition.^27^ In this study, we have shown that, when apoptosis is suppressed, persisting loser cells are still eliminated from the epiblast during the peri-implantation stages mostly through cell sorting (Figure 7K). These findings reveal that mouse embryos possess a two-layered quality control mechanism during epiblast formation that safeguards embryonic development. In the first mechanism, cell competition rapidly eliminates suboptimal cells as losers as they arise. When this first mechanism fails, surviving loser cells transiently disrupt the organization of epiblast and PrE cells at E4.25. By E4.75, however, most persisting loser cells are sorted out from the epiblast by impaired E-cadherin junction maturation, allowing proper segregation of epiblast and PrE cells to recover. Any remaining loser cells are subsequently eliminated from the epiblast through cell sorting or necroptosis-like cell death during epiblast elongation at the early post-implantation stage. Notably, elimination of suboptimal cells from epiblast via cell sorting also occurs in early post-implantation embryo models,^56^ suggesting that cell sorting-mediated loser cell elimination is not specific to apoptosis inhibited condition, but a general mechanism of epiblast quality control. Thus, this back-up sorting quality control mechanism during mouse epiblast formation likely contributes to the robustness of early mouse embryogenesis.

Comparing our findings with those in zebrafish embryos highlights why mammalian embryos can recover from impaired apoptosis during early development. In zebrafish embryos, inhibition of loser cell elimination through apoptosis distorts the anteroposterior Wnt/β-catenin and dorsoventral Shh signaling gradients, leading to abnormal morphogenesis and mis-patterning of the neural tube and somites in larvae.^21,22^ Notably, the frequencies of abnormalities in early embryos and larvae are similar,^21,22^ indicating that loser cells are not efficiently eliminated in subsequent development. Conversely, in mouse pre- and peri-implantation epiblasts, the frequency of abnormalities decreases markedly between the pre- and post-implantation stages. It is likely that slower pace of mouse embryonic development, together with the small size of the epiblast, provides sufficient time for loser cells to be excluded from the epiblast through cell sorting, thus reducing the frequency of abnormalities.

Our study revealed that reduced E-cadherin-mediated cell–cell adhesion contributes to loser cell elimination through cell sorting (Figure 7). Normally, E-cadherin-mediated cell–cell adhesion maturates between the early and mid-blastocyst stages through cluster formation along the cell surface, which increases cell–cell adhesive strength, or avidity.^43,57,58^ By contrast, persisting loser cells fail to undergo this clustering, indicating that they have weaker cell–cell adhesion. Although the mechanisms underlying the failure of E-cadherin clustering in loser cells remain unknown, their developmental delay^27^ likely contributes to this defect. Cadherin clustering is regulated post-transcriptionally through cis and trans interactions between cadherin molecules,^59–61^ as well as through linkages to actin filaments via α-catenin.^61–63^(Reviewed in^57^) Notably, in preimplantation embryos, E-cadherin-mediated compaction can be prematurely induced by inhibiting protein synthesis or activation of protein kinase C,^64,65^ demonstrating that junction maturation can be triggered post-transcriptionally by stage-specific changes in metabolism and/or signaling. Thus, similar developmental shifts in metabolism or signaling may govern E-cadherin clustering during epiblast formation, explaining why developmentally delayed loser cells fail to mature their junctions.

Our finding that loser cells with weaker cell–cell adhesion are excluded from the strongly cohesive epiblasts broadly consistent with the differential adhesion hypothesis (DAH).^47^ According to the DAH, cells with high cadherin expression and strong adhesion are enveloped by cells with lower expression of the same cadherin and weaker adhesion.^47,66^ However, rather than acting primarily through direct molecular binding energy, cadherins have been shown to govern cell sorting by coupling neighboring cell cortices to modulate localized interfacial tension at cell–cell contacts.^50^ Consistent with this mechanism, we showed that experimentally reducing E-cadherin function in mosaic embryos triggered the sorting and elimination of targeted cells from the epiblast. However, our Cellular Potts Model (CPM) simulations revealed that differential interfacial tension alone only leads to partial elimination of loser cells within the developmental window of the peri-implantation embryo. Instead, efficient elimination requires coupling differential interfacial tension with increased cell fluidity of loser cells. Our observation that loser cells adopt a mechanically deactivated (mechano-OFF) state provides a plausible cellular basis for this predicted increase in fluidity, as the mechano-OFF state is associated with reduced cortical tension and enhanced cell deformability. Moreover, because weakened E-cadherin adhesion itself helps induce these mechano-OFF features, reduced E-cadherin function in loser cells may play a dual role by simultaneously generating differential interfacial tension and promoting more deformable, fluid-like cell behavior. Notably, it was shown that sorting of PrE cells from the epiblast similarly requires elevated fluidity of PrE cells,^49^ suggesting that shared biophysical mechanisms may operate during both segregation of PrE cells and the subsequent elimination of persisting loser cells.

## Limitation of this study

In this study, we have shown that reduced E-cadherin-mediated cell–cell adhesion promotes the elimination of persisting loser cells from the epiblast. However, the mechanism underlying the reduction remains unexplored. Furthermore, to trace the fates of endogenous loser cells, we used *Plk2^CreERT^*^2^*;R26RR* mouse embryos, in which only a fraction were labeled. Because this partial labeling may not capture the full spectrum of loser cell behaviors, additional mechanisms not identified in this study may also contribute to the elimination of persisting loser cells. Finally, as labeled loser cells become detectable only after E4.5 in this system, alternative labeling methods would therefore be useful for investigating elimination of endogenous loser cells before E4.5.

## Resource availability

### Lead contact

Requests for further information and resources should be directed to, and will be fulfilled by, the lead contact, Hiroshi Sasaki.

### Materials availability

Materials generated in this study can be made available upon request.

### Data and code availability

The RNA-seq datasets generated in this study have been deposited at NCBI Gene Expression Omnibus (GEO) as GSE357876. The code used to implement the computational model is publicly available and can be found at https://github.com/DominicDevlin/Mouse-Embryo-BaxKO-Model.

## Supporting information

list of supplemental materials

## Acknowledgments

We thank Dr. Takafumi Ichikawa and Takashi Hiiragi for technical advice and support for 3D-geec, Dr. Ken-ichi Yagami and RIKEN BRC for *R26GRR* mouse, Dr. Kosuke Yusa and the Wellcome Trust Sanger Institute for the pPB-LR51-EF1a-puroCas9 plasmid; Dr. Nancy L. Craig and the Wellcome Trust Sanger Institute for the pCMV-hyPBase plasmid; Dr. Feng Zhang and Addgene for pX330 plasmid. This work was supported by JSPS KAKENHI (grant numbers JP19H04778, JP20H03261, JP21H05288, JP26K020167) to H. Sasaki, (grant number JP23K05782) to H. Shimojo, (grant number JP26H00951) to S.I.. Bioscience Research Grant from Takeda Science Foundation to H. Sasaki, Medical Research Grant from Takeda Science Foundation to H. Shimojo, and JST SPRING (grant number JPMJSP2138) to R.S.

## Author contributions

Conceptualization, R.S. and H. Sasaki; methodology, R.S., M.H., D.D., H. Shimojo, S.I, and H. Sasaki; Investigation, R.S., D.D., and H. Sasaki; writing – original draft, R.S. and H. Sasaki.; writing – review & editing, R.S., M.H., D.D., H. Shimojo, S.I, and H. Sasaki; funding acquisition, R.S., M.H., D.D. H. Shimojo, S.I, and H. Sasaki; resources, R.S., M.H., and H. Sasaki.; supervision, S.I, and H. Sasaki

## STAR★Methods

### Experimental model and study participant details

#### Mice

All animal experiments were performed at the Graduate School of Frontier Biosciences, The University of Osaka and were approved by the Animal Care and Use Committee of the Graduate School of Frontier Biosciences, The University of Osaka. All recombinant DNA experiments were approved by the Gene Modification Experiments Safety Committee of The University of Osaka. Mouse lines used in this study were: B6D2F1/Slc ([C57BL/6NCrSlc x DBA/2CrSlc]F1, hereafter referred to as BDF1), ICR/Slc (Japan SLC, Japan), *R26-DsRed* (this study), *R26RR* (this study)*, Plk2^CreERT2^* (this study), and *TetON-EcadΔECD* (this study). BDF1 female mice were either purchased from Japan SLC (Japan) or produced in-house by crossing C57BL/6N Slc (Japan SLC) females with DBA/2N Slc (Japan SLC) males. All mice were housed and maintained in environmentally controlled rooms at the animal facility of the Graduate School of Frontier Biosciences, The University of Osaka with a 12h–12h light/dark cycle and ad libitum access to food and water.

#### R26-DsRed mouse

*R26-DsRed* mice were generated by removing the GFP cassette from *R26GRR* mice^67^ by introducing NLS-Cre mRNA into *R26GRR* zygotes by electroporation.^68^

#### R26RR mouse

*R26RR mice* were generated by disrupting the *GFP* gene of *R26GRR* mice^67^ by introducing Cas9 protein and sgRNA targeting 5’-GGGCGAGGAGCTGTTCACCG-3’ into *R26GRR* zygotes by electroporation.^38^

#### Plk2^CreERT2^ mouse

We generated a knock-in mouse line expressing *CreER^T2^* ^69^ downstream of the endogenous *Plk2* locus on the background of a Cre reporter, *R26RR*. Specifically, the Plk2-CreER^T2^ targeting vector was designed with 600 bp 5′ and 360 bp 3′ homology arms flanking an IRES-CreER^T2^ cassette, with synthetic (syn) target sequences positioned at the outer edges of the homology arms to facilitate efficient knock-in.^70^ First, a 960 bp genomic fragment surrounding the *Plk2* stop codon was cloned into a pCR backbone vector (Thermo fisher scientific). The *IRES-CreER^T2^* fragment was inserted immediately downstream of the *Plk2* stop codon using the NEBuilder HiFi DNA Assembly Master Mix (New England Biolabs). The resulting Plk2-IRES-CreER^T2^ donor plasmid (10 ng/µL) was co-injected with *Plk2* crRNA (25 ng/µL), syn-crRNA (25 ng/µL), and Cas9 protein (100 ng/µL) into the pronuclei of 1-cell zygotes obtained from crosses between BDF1 females and homozygous *R26RR* Cre-reporter males. The crRNA sequences targeting *Plk2* and *syn* (FASMAC, Japan) are as follow (repeat sequence are underlined):

#### *Plk2* crRNA

5′-CAGUGGAAAAGAGUCCCAUGGUUUUAGAGCUAUGCUGUUUUG-3′ *Syn* crRNA: 5’-GCUGUCCCCAGUGCAUAUUCGUUUUAGAGCUAUGCUGUUUUG-3’

The injected zygotes were transferred into pseudopregnant ICR females and carried to term. Founder pups were genotyped by PCR using specific primers (Eurofins Genomics, Japan) to identify successfully targeted knock-in alleles:

Forward: 5′-GAGATAGAGCCAGGAATCTTGAGGCC-3′ Reverse: 5′-TCACAGTTAAGCAGCCAAAAGCTGC-3′

To induce CreER^T2^-mediated recombination, *Plk2^CreERT2^;R26RR* embryos were cultured in advanced IVC medium containing 1 µg/ml 4-hydroxytamoxifen (4-OHT) for 10–12 h from the mid-blastocyst stage.

#### TetON-EcadΔECD mouse (R26-rtTA/+;Tg(TRE-EcadDECD/EGFP) mouse)

The TetON mouse line was generated as previously described.^71^ The bidirectional expression plasmid, pPB-BI-TRE3G-EcadΔECD/EGFP, consisting of PiggyBac (PB) terminal repeats flanking an EGFP cDNA, a TRE 3G bidirectional promoter, and E-cadherin cDNA lacking the extracellular domain was constructed. *R26-rtTA*/+ ES cells^71^ were co-transfected with pCMV-hyPBase,^72^ and pPB-BI-TRE3G-EcadΔECD/EGFP, using Lipofectamine 2000 (Thermo Fisher Scientific) as described previously.^73^ The ES cell colonies were treated with 1 µg/ml Dox for 1 day, and individual GFP-positive colonies were manually picked under a fluorescence microscope. The isolated clones were expanded and named *TetON-EcadΔECD/EGFP* ES cell lines. These ES cells were used to generate chimeric mice. Chimeric founder mice were crossed with BDF1 females and resulting F1 males were crossed with BDF1 females to obtain *TetON*-*EcadΔECD* embryos.

Control ⬄ E-cadΔECD mosaic embryos were generated by microinjecting Cas9 protein and an sgRNA targeting *rtTA* (5’-GAACGCGAGCTGATTTTCCA-3’) into one blastomere of 2-cell stage embryos. E-cad-ΔECD embryos were treated with 100 ng/ml Dox in advanced IVC medium from the early blastocyst stage to induce E-cadΔECD and EGFP expression.

### Method details

#### Collection and culture of preimplantation embryos

Collection of zygotes and culture of preimplantation embryos were performed according to a standard protocol^74^ with minor modifications as described previously.^33^ Superovulation was induced in 3-week-old (P21–25) BDF1 female mice by intraperitoneal injection of 10 IU equine Serotropin (PMSG, ASKA Pharmaceutical, Tokyo, Japan), followed 46–48 hours later by 10 IU Gonatropin (hCG, ASKA Animal Health). Superovulated BDF1 female mice were crossed with BDF1 males. On the next day, embryos were collected from the ampulla of the oviducts in M2 medium and were transferred into drops of M2 medium containing hyaluronidase to remove cumulus cells. The collected embryos were washed three times in M2 medium and then transferred into 10 μL of KSOM^AA^ medium (ARK Resource) in 72-well Nunc MiniTrays (Thermo Fisher Scientific), covered with 5 μL of mineral oil. The embryos were cultured at 37°C under 5% CO_2_ conditions.

#### Peri- to post-implantation embryo culture

For live-imaging analysis during peri- to early post-implantation stages, the embryos were cultured using a continuous *in vitro* culture system described previously.^33^ Briefly, preimplantation embryos were cultured in KSOM^AA^ medium up to the early blastocyst stage. Then, embryos were cultured in advanced IVC medium^75^ (CMRL (Thermo Fisher Scientific, 11530037) supplemented with 1×B27 (Thermo Fisher Scientific, 17504044), 1×N2 (Thermo Fisher Scientific, 17502048), penicillin (100 units/ml)/streptomycin (100 μg/ml), 2 mM GlutaMAX (Thermo Fisher Scientific, 35050-061), 1 mM sodium pyruvate (Thermo Fisher Scientific, 11360039), 1×MEM Amino Acids (Thermo Fisher Scientific, 11130-051), 1×MEM Non-Essential Amino Acids (Thermo Fisher Scientific, 11140-050), and 1.8 mM glucose (Sigma, G8644)) at the early blastocyst stage. At the mid-blastocyst stage, the zona pellucida was removed by treatment with acid Tyrode’s solution (Sigma-Aldrich, T1788) followed by three washes in M2 medium. The embryos were then cultured in advanced IVC medium supplemented with 10% fetal bovine serum (FBS) until they reached the late blastocyst stage. At the late blastocyst stage, the mural TE was surgically removed using disposable 32G short needles (Dentronics, 207290282) attached to 1 ml syringes. The dissected embryos, comprising the inner cell mass (ICM) and polar TE, were embedded in a 40 μl Matrigel-collagen mixture^40^ (3.0 mg/ml Matrigel (Corning, 356230), 0.3 mg/ml rat-tail collagen (Corning, 354236), and IVC0 (Advanced DMEM/F12 (Thermo Fisher Scientific, 12634-010) supplemented with 2 mM GlutaMAX (Thermo Fisher Scientific, 35050-061))) and incubated for 30 min at 37°C under 5% CO_2_.

Subsequently, 400 μL of IVC1 medium^76^ (Advanced DMEM/F12 (Thermo Fisher Scientific, 12634-010) supplemented with 20% (vol/vol) heat-inactivated FBS, 2 mM GlutaMAX, penicillin (100 units/ml)/streptomycin (100 μg/ml), 1×ITS-X (10 mg per liter insulin, 5.5 mg per liter transferrin, 0.0067 mg per liter sodium selenite, and 2 mg per liter ethanolamine) (Thermo Fisher Scientific, 51500-056), 8 nM β-estradiol (Sigma-Aldrich, E8875), 200 ng/ml progesterone (Sigma-Aldrich, P8783), and 25 μM *N*-acetyl-L-cysteine (Sigma-Aldrich, A7250)) was added and overlaid with mineral oil. Embryos were cultured in film-bottom dishes (Matsunami Glass, FD20301).

#### sgRNA design and synthesis

To efficiently generate F0 knockout embryos, we used triple target CRISPR method.^77^ The sgRNA sequences were designed using the CRISPR-Cas9 guide RNA design checker (Integrated DNA Technologies; IDT), CrisPICK (Broad Institute), and the mm10 CRISPR target database.^77^ sgRNAs were prepared as described previously.^33^ Briefly, the DNA template for *in vitro* transcription was amplified with PCR using KOD FX Neo DNA polymerase (TOYOBO, KFX-201) with a target-specific forward primer consisting of sequences of 18-bp T7 promoter, 20-bp target, and first 30-bp of the sgRNA scaffold, a common reverse primer (5′-AAAAGCACCGACTCGGTGCCACTTTT-3′), and the pX330-U6-Chimeric_BB-CBh-hSpCas9 plasmid (a gift from Feng Zhang, Addgene plasmid #42230) as a template for the sgRNA scaffold. Target-specific forward primers (with target sequences underlined) are listed below:

*Yap1* sgRNAs:

5’-TTAATACGACTCACTATAGACGTGCACGACCTGGTGGCGTTTTAGAGCTAGAAATAGCAAGTTAAAAT-3’, 5’-TTAATACGACTCACTATAGAGTGAGCTCGAACATGCTGGTTTTAGAGCTAGAAATAGCAAGTTAAAAT-3’, 5’-TTAATACGACTCACTATAGATGATGTACCACTGCCAGCGTTTTAGAGCTAGAAATAGCAAGTTAAAAT-3’

*Bax* sgRNAs^33^:

5’-TTAATACGACTCACTATAGTTTCATCCAGGATCGAGCAGTTTTAGAGCTAGAAATAGCAAGTTAAAAT-3’, 5’-TTAATACGACTCACTATAGATGATTGCTGACGTGGACAGTTTTAGAGCTAGAAATAGCAAGTTAAAAT-3’, 5’-TTAATACGACTCACTATAGAGCTGATCAGAACCATCATGTTTTAGAGCTAGAAATAGCAAGTTAAAAT-3’

*DsRed* sgRNAs (used as controls):

5’-TTAATACGACTCACTATAGAGTTCGAGATCGAGGGCGAGTTTTAGAGCTAGAAATAGCAAGTTAAAAT-3’, 5’-TTAATACGACTCACTATAGACAGGATGTCCCAGGCGAAGTTTTAGAGCTAGAAATAGCAAGTTAAAAT-3’, 5’-TTAATACGACTCACTATAGGGGTGCTTCACGTACACCTGTTTTAGAGCTAGAAATAGCAAGTTAAAAT-3’

*rtTA* sgRNA:

5’-TTAATACGACTCACTATAGAACGCGAGCTGATTTTCCAGTTTTAGAGCTAGAA ATAGCAAGTTAAAAT-3’

The amplicons were purified via ethanol precipitation. Subsequently, sgRNA was synthesized using the MEGA shortscript T7 Transcription Kit (Thermo Fisher Scientific, AM1354). The synthesized sgRNA was purified by phenol:chloroform:isoamyl alcohol extraction followed by isopropanol precipitation and was resuspended in RNase-free water.

### Genome editing of zygotes

F0 *Bax* knockout embryos were generated by genome editing of BDF1 zygotes by introducing CRISPR/Cas9 system with electroporation as described previously.^33^ Control embryos were generated by using three sgRNAs targeting the *DsRed* sequence.^78^

### Embryo transfer

Transfer of manipulated embryos into pseudopregnant mice was performed according to a standard protocol.^74^ ICR females were mated with vasectomized ICR males, and those exhibiting a vaginal plug on the following morning were designated as day 0.5 of pseudopregnancy (E0.5). 2-cell or 8-cell embryos were transferred into the oviducts of E0.5 recipients. For post-implantation analysis of aggregation chimeric embryos at E5.5, early or mid-blastocysts were transferred into the uterine horns of E2.5 recipients.

### Recovery of peri- and post-implantation embryos

The timing of embryo recovery was determined based on the embryonic day of pseudopregnant recipients. Recipients were sacrificed, and the uterine horns were harvested and placed into dissection medium^40^ (Dulbecco’s modified Eagle medium [DMEM; Gibco, 11054020] supplemented with 15% heat-inactivated FBS [Sigma, 172012], 2 mM GlutaMAX [Thermo Fisher Scientific, 35050061], and 10 mM HEPES [pH 7.4]) in a 35-mm dish (Falcon, 353001). At E4.25-E4.75, embryos were recovered using Dumont #55 forceps from implantation sites identified as dark spots. At E5.5 and E6.5, embryos were isolated by opening the decidua. Reichert’s membrane was removed to prevent interference with the subsequent immunofluorescence process.

### Generation of aggregation chimera embryos

Chimeric embryos were generated by aggregating *R26-DsRed* embryos with wild-type, *Yap1* KO or *Yap1;Bax* dKO embryos at the 8-cell stage, as previously described.^39^ *Yap1* KO and *Yap1;Bax* DKO embryos were generated by electroporation of zygotes. At the 8-cell stage, the zona pellucida of these embryos was removed by treatment with Acidic Tyrode’s solution (Sigma). The zona-free embryos were incubated in Ca^2+^/Mg^2+^-free M2 medium and dissociated into blastomeres by gentle, repeated mouth pipetting. Four blastomeres each from a *R26-DsRed* embryo and a wild-type, *Yap1* KO or *Yap1;Bax* dKO embryo were co-cultured together in a small depression filled with KSOM^AA^ medium under mineral oil to form a single aggregated chimeric embryo.

### Immunofluorescence staining and confocal image acquisition

Immunofluorescence staining of embryos was performed as previously described.^33^ Briefly, the pre- and post-implantation embryos were fixed with 4% paraformaldehyde (PFA) in Dulbecco’s phosphate-buffered saline (PBS) for 10 and 15 minutes, respectively, at room temperature. After that, embryos were washed and permeabilized in 0.1% Triton X-100 in PBS (PBST) for 10 minutes at room temperature. These embryos were incubated with blocking solution consisting of 2% Donkey serum in 0.1% PBST for 30 minutes at room temperature. Subsequently, embryos were incubated overnight at room temperature in the dark with primary antibodies diluted in blocking solution. Primary antibodies against SOX2 (Cell Signaling, 23064S), Cleaved caspase-3 (Cell Signaling, 9579), NANOG (Invitrogen, 14-5761-80), γ-Tubulin (Sigma, T6557), pMLKL (Ser345) (Merck Millipore, MABC1158), Amot ^79^, E-cadherin ICD (BD Transduction, 610181), and β-catenin (Upstate, 05-665) were used at a dilution of 1:100. OCT3/4 (MBL, PM048), α-Tubulin-FITC (Sigma, F2168), YAP1 (Abnova, H00010413-M01), SOX17 (R&D Systems, AF1924), SOX2 (R&D Systems, AF2018), GATA6 (R&D Systems, AF1700), and E-cadherin (Takara, M108) were used at a dilution of 1:200. The embryos were washed twice with 0.1% PBST for 5 minutes each, then incubated with secondary antibodies diluted and Hoechst 33342, each diluted 1:1000 in 0.1% PBST for 5-8 h for pre-implantation embryos or overnight for post-implantation embryos at room temperature in the dark. The following secondary antibodies were used: donkey anti-rabbit IgG Alexa Fluor Plus 555 (Thermo Fisher Scientific, A32794), donkey anti-goat IgG Alexa Fluor 488 (Thermo Fisher Scientific, A11055), donkey anti-mouse IgG Alexa Fluor plus 555 (Thermo Fisher Scientific, A32773), donkey anti-rabbit IgG Alexa Fluor 647 (Thermo Fisher Scientific, A31573), donkey anti-goat IgG Alexa Fluor 647 (Thermo Fisher Scientific, A21447), donkey anti-rat IgG Alexa Fluor 488 (Thermo Fisher Scientific, A21208), donkey anti-mouse IgG Alexa Fluor 488 (Thermo Fisher Scientific, A32766), and donkey anti-rat IgG Alexa Fluor 647 (Thermo Fisher Scientific, A48272).

For image acquisition, embryos were washed twice with 1% bovine serum albumin (BSA) in PBS for 5 minutes each and mounted in a small drop of PBS under mineral oil on a glass-bottomed dish (IWAKI, 3911-035). Confocal images were acquired using one of the following three confocal microscope systems: a Nikon Eclipse Ti2 inverted microscope equipped with a 40×/1.25-NA water-immersion objective (Nikon Solutions), a dragonfly spinning-disk confocal unit, and a Zyla sCMOS camera (Oxford instruments), an inverted Nikon A1 point-scanning confocal microscope system, or an inverted Nikon Eclipse Ti2 microscope equipped with a Yokogawa CSU-W1 spinning-disk confocal unit and a Hamamatsu CMOS camera ORCA Flash 3.0.

### *In situ* hybridization chain reaction (HCR)

To visualize RNA expression, *in situ* hybridization reaction was performed according to manufacturer’s (Molecular Instruments) and previous described protocol with minor modifications.^80^ Briefly, embryos were fixed in 4% PFA in PBS and permeabilized with 1% PBST for 30 min on ice. After washing with 0.1% PBST, embryos were pre-incubated with hybridization buffer for 30 min at 37°C. Embryos were then transferred into hybridization buffer containing the specific prob sets, covered with mineral oil to prevent evaporation, and incubated overnight at 37°C. Custom HCR probe sets (Molecular Instruments), each consisting of 20 split-probe pairs, were designed to target mouse *Plk2* mRNA. The following day, embryos were washed with probe wash buffer and 5×SSCT (5×Sodium chloride sodium citrate containing 0.1% Tween-20) and pre-incubated with amplification buffer for 30 min at room temperature. Embryos were subsequently incubated with fluorophore-labeled hairpin pairs (h1 and h2) in amplification buffer overnight at room temperature in the dark. For combined protein detection, immunofluorescence staining was sequentially performed after completion of the HCR amplification step.

### Time-lapse imaging

For time-lapse imaging of post-implantation embryos, embryos were cultured using 3D-geec in a 35-mm film-bottom dish (Matsunami Glass, FD20301). ^33,40^ Pre-implantation embryos were cultured in phenol red-free MEMα-based IVC medium instead of Advanced-IVC medium to minimize background autofluorescence. During time-lapse imaging, the embryos were cultured in IVC1 medium for 2 days. Time-lapse confocal images of embryos were acquired using a Nikon Ti2 inverted microscope (Nikon Solutions) equipped with a 40×/1.25-NA silicon-immersion objective (Nikon Solutions), a CO2 incubator, a CSU-W1 spinning-disk confocal unit (Yokogawa, Tokyo, Japan), and an iXon-Ultra EM-CCD camera (Oxford Instruments), as described previously.^33^ The embryos were imaged every 10 min in 130 µm image stacks, with 65 z-sections collected at each time point at 2-µm intervals. Time-lapse movies were processed using NIS-Elements AR (Nikon solutions) and Imaris software (Bitplane, Belfast, UK).

### Data processing and quantification of confocal images

The fluorescence intensity of nuclear localized proteins and cell numbers were analyzed using Imaris software (Bitplane, Belfast, UK). Nuclear positions were determined based on Hoechst signals, and spherical spots with a 5-µm diameter were placed on each nucleus within the regions of interest. To correct for Z-dependent signal attenuation, the fluorescence intensity was normalized by dividing by the Hoechst intensity within the same nucleus. The fluorescence intensity of membrane localized proteins was quantified using Fiji^81^ / ImageJ^82^. Line ROIs were drawn along the plasma membranes to obtain fluorescence intensity profiles using Fiji/ImageJ. The line profile data were analyzed using custom Python scripts based on the scipy.signal library. Peaks and valleys were identified using the find_peaks function with an adaptive prominence threshold.

### RNA sequence

Early blastocysts were collected at E3.5 by flushing the uteri with M2 medium and cultured in KSOM containing either 0.04% DMSO (control) or 200 µM Z-VAD-FMK for two days *in vitro* to reach the late blastocyst stage. The late blastocysts were then transferred to M2 medium containing cold-active protease (CAP; Bacillus licheniformis-derived protease, final concentration: 10 mg/mL) supplemented with 5 mM EDTA and incubated at room temperature for 3–5 min. The embryos were subsequently pipetted vigorously through a glass capillary (inner diameter: 50–70 µm) to disrupt the integrity of the trophectoderm and release the ICM as an intact cell cluster. For each condition, ICM clusters isolated from 20 embryos were pooled and lysed in 50 µL of QIAzol (Qiagen). Total RNA was extracted using a miRNeasy Micro Kit (Qiagen, Valencia, CA, USA). Full-length cDNA was generated using a SMART-Seq HT Kit (Takara Bio) according to the manufacturer’s instructions. An Illumina library was prepared using a NexteraXT DNA Library Preparation Kit (Illumina) according to SMARTer kit instructions. Sequencing was performed on an Illumina HiSeq 3000 sequencer (Illumina) in the 100-base paired-end mode. Sequenced reads were mapped to the mouse reference genome sequences (mm10) using TopHat version 2.1.1. The fragments per kilobase of exons per million mapped fragments (FPKM) was calculated using Cuffnorm version 2.2.1.

### Loser cell marker screening

Candidate loser cell markers were selected from bulk RNA-seq data of control and Z-VAD-FMK-treated ICMs based on three criteria: (1) more than 10-fold upregulation upon Z-VAD-FMK treatment, (2) FPKM < 10 in control ICMs, and (3) FPKM > 50 in Z-VAD-FMK-treated ICMs. After excluding non-coding RNAs, 20 candidate genes were identified. These 20 candidates were further screened based on their expression profiles in previously published datasets. Genes were retained if they were also present in the list of genes selectively expressed in loser cells of E5.5 post-implantation embryos, as identified using the FindMarkers function in Seurat with default parameters (E-MTAB-8640).^26^ These genes were further filtered by visual inspection of violin plots to select those showing little or no expression in the ICMs of normal E3.5 and E4.5 blastocysts (GSE159030).^32^ This additional filtering yielded five genes (*Plk2*, *Ddit4l*, *Hspa1a*, *Tppp3*, and *Cd24a*). Of these five genes, *Plk2* was selected as the loser cell marker because it exhibited both the highest expression level in Z-VAD-FMK-treated ICMs and the greatest upregulation in E5.5 loser cells.

### Analysis of published scRNA-seq data

The scRNA-seq datasets from previous studies of (GSE159030)^32^ for E3.5 and E4.5 ICM, (GSE121708)^35^ for E4.5, E5.5 and E6.5 epiblast, and (E-MTAB-8640)^26^ for E5.5 embryos cultured *in vitro* for 16 hours with or without caspase inhibitor, were re-analyzed. Ensembl gene IDs were mapped to corresponding gene symbols. Downstream analysis and data visualization were performed using the R software environment with the Seurat^83^, ggplot2^84^, and patchwork packages.

### Statistical analysis

Statistical analyses were performed using Python (version 3.13.5), as previously described.^33^ Details of specific statistical tests and sample size are indicated in the respective figure legends and figures.

## Legends to supplementary figures

**Figure S1. Abnormalities in *Bax* KO embryos are largely resolved by the early post-implantation stage, related to Figure 1**

(A) Expression levels of the pro-apoptotic genes *Bax*, *Bak1*, and *Bok* in the E3.5 ICM and E4.5 epiblast and PrE cells.^32^ Horizontal lines indicate mean values.

(B) Representative z-projection images of control and *Bax* KO embryos treated with DMSO or etoposide, stained for SOX2 (magenta) and cleaved caspase-3 (white). White dashed lines indicate embryo outlines. Scale bars, 20 µm.

(C) Quantification of the number of cleaved caspase-3-positive cells in control and *Bax* KO embryos treated with DMSO or etoposide shown in (B). \*\*\**p* < 0.001; n.s., not significant (Two-way ANOVA followed by Tukey’s HSD test).

(D) Quantification of SOX2 and SOX17 expression levels in control and *Bax* KO embryos at the late blastocyst stage shown in Figure 1C. Each dot represents an individual cell.

(E) Expression levels of pro-apoptotic genes in the epiblast at E4.5, E5.5, and E6.5.^35^ Horizontal lines indicate mean values.

(F) Representative images of control and *Bax* KO embryos at E5.5 stained for SOX2 (magenta) and cleaved capase-3 (white). Scale bars, 50 µm.

(G) Quantification of the number of cleaved capase-3-positive cells in control and *Bax* KO embryos at E5.5 shown in (F). n.s., not significant (two-tailed unpaired Welch’s *t*-test).

(H) Representative images of control and *Bax* KO embryos at E6.5 stained for SOX2 (magenta) and cleaved caspase-3 (white). Scale bars, 50 µm.

(I) Quantification of the number of cleaved capase-3-positive cells in control and *Bax* KO embryos at E6.5 shown in (H). n.s., not significant (two-tailed unpaired Welch’s *t*-test).

**Figure S2. Loser cells are largely eliminated from the epiblast during the peri-implantation stage, related to Figure 2**

(A) Quantification of SOX2 and SOX17 fluorescence intensities shown in Fig. 2C. Each dot represents an individual cell.

(B) Proportion of embryos exhibiting defects in epiblast–PrE cell sorting in control and *Bax* KO embryos during peri-implantation stages. Numbers within each segment indicate the number of embryos in each category. n.s., not significant (Pairwise Fisher’s exact test with Holm correction).

(C–E) Quantification of Δ*r,* representing the difference in relative distance between epiblast and PrE cells, at E4.25 (C), E4.5 (D), and E4.75 (E). \**p* < 0.05; n.s., not significant (two-tailed unpaired Welch’s *t*-test).

**Figure S3. Expression of loser-specific genes, related to Figure 4**

(A) Schematic of experimental design.

(B) UMAP plot of the scRNA-seq data of E5.5 mouse embryos cultured for 16 h with or without a caspase inhibitor, Z-VAD-FMK (accession number E-MTAB-80-640). ^26^ The clusters EPI_1/EPI_2 and EPI_3 likely correspond to the Normal (winner) epiblast and Intermediate clusters, respectively.

(C) UMAP plot showing expression of *Plk2* in E5.5 mouse embryos.

(D) Violin plot showing expression levels of *Plk2* in E3.5 ICM and E4.5 epiblast (EPI) and PrE.^32^

**Figure S4. Expression of cadherins in normal embryos, related to Figure 5**

(A) Expression levels of cadherin genes in E3.5 and E4.5 embryos.^32^

(B) Expression levels of cadherin genes in E4.5, E5.5, and E6.5 epiblast.^35^ Horizontal lines indicate mean values.

(C) Quantification of E-cadherin fluorescence intensity at cell–cell junctions in the ICM/epiblast at early, mid, and late blastocyst stages shown in Figure 5A–5C. \*\*\**p* < 0.001; n.s., not significant (one-way ANOVA followed by Tukey’s multiple-comparison test).

**Figure S5. Reduced E-cadherin-mediated cell–cell adhesion promotes cell sorting, related to Figure 6**

(A) Representative images of control and E-cadΔECD embryos at the late blastocyst stage, stained for intracellular domain (ICD) of E-cadherin (white). Scale bars, 20 µm.

(B) (i, ii) Representative images of control (i) and E-cadΔECD (ii) embryos at the late blastocyst stage stained for β-catenin (cyan). Scale bars, 20µm. (iii, iv) Enlarged images of the junctions indicated by dashed lines in (i) and (ii), respectively. Scale bars, 5 µm. (v, vi) Representative line intensity profiles of β-catenin signals along the cell membranes shown in (iii) and (iv), respectively.

(C) Quantification of β-catenin fluorescence intensity shown in (B). \*\*\**p* < 0.001 (two-tailed unpaired Welch’s *t*-test).

(D) Quantification of *h* values shown in (B-v, B-vi). \*\*\**p* < 0.001 (two-tailed unpaired Welch’s *t*-test).

(E, F) Loser cell motility has a small effect on loser cell elimination efficiency in the *Bax* KO computational model. Zero loser cell motility is shown in bold. The dashed vertical line is the boundary at which loser-epiblast interfacial tension becomes unrealistic. Each data point is an average of 1,000 replicate simulations. As loser-epiblast interfacial tension increases, so does loser interfacial tension with other cells (controlled by parameter α, see Text S1). (E) shows elimination efficiencies when the loser and epiblast cell perimeter lengths (fluidity) are equal. (F) shows elimination efficiencies when loser cell perimeter length is increased by 9% for all data points.

