## Supplementary material for "Cell sorting provides a second layer of quality control during epiblast formation": Figures S1-S5

### Supplemental Figures

#### Figure S1-S5

### Figure S1

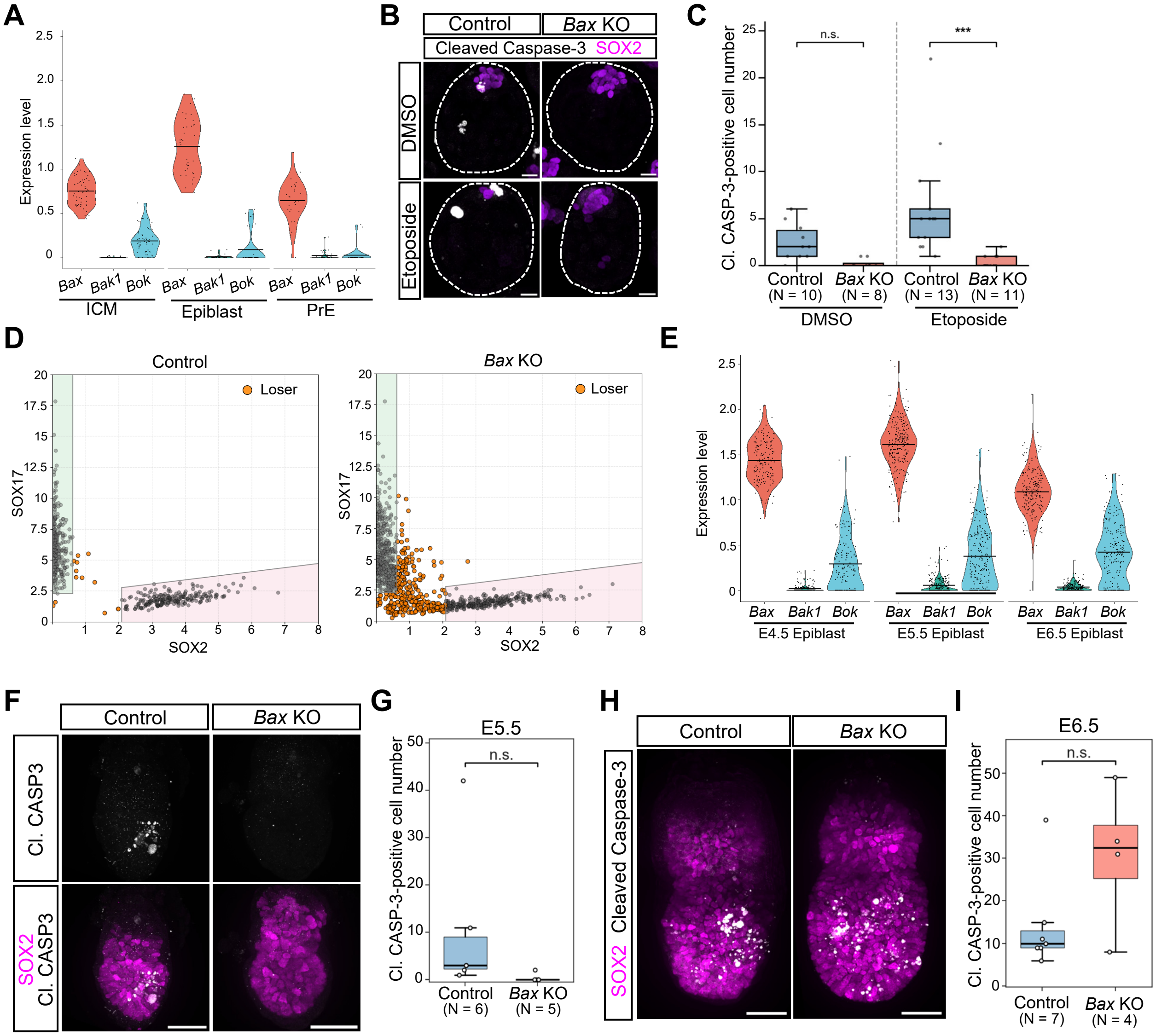



**Figure S1. Abnormalities in *Bax* KO embryos are largely resolved by the early post-implantation stage, related to Figure 1**

(A) Expression levels of the pro-apoptotic genes *Bax*, *Bak1*, and *Bok* in the E3.5 ICM and E4.5 epiblast and PrE cells.[1] Horizontal lines indicate mean values.

(B) Representative z-projection images of control and *Bax* KO embryos treated with DMSO or etoposide, stained for SOX2 (magenta) and cleaved caspase-3 (white). White dashed lines indicate embryo outlines. Scale bars, 20 μm.

(C) Quantification of the number of cleaved caspase-3-positive cells in control and *Bax* KO embryos treated with DMSO or etoposide shown in (B). ***$p < 0.001$; n.s., not significant (Two-way ANOVA followed by Tukey’s HSD test).

(D) Quantification of SOX2 and SOX17 expression levels in control and *Bax* KO embryos at the late blastocyst stage shown in Figure 1C. Each dot represents an individual cell.

(E) Expression levels of pro-apoptotic genes in the epiblast at E4.5, E5.5, and E6.5.[2] Horizontal lines indicate mean values.

(F) Representative images of control and *Bax* KO embryos at E5.5 stained for SOX2 (magenta) and cleaved capase-3 (white). Scale bars, 50 μm.

(G) Quantification of the number of cleaved capase-3-positive cells in control and *Bax* KO embryos at E5.5 shown in (F). n.s., not significant (two-tailed unpaired Welch’s t-test).

(H) Representative images of control and *Bax* KO embryos at E6.5 stained for SOX2 (magenta) and cleaved caspase-3 (white). Scale bars, 50 μm.

(I) Quantification of the number of cleaved capase-3-positive cells in control and *Bax* KO embryos at E6.5 shown in (H). n.s., not significant (two-tailed unpaired Welch’s *t*-test).

### Figure S2

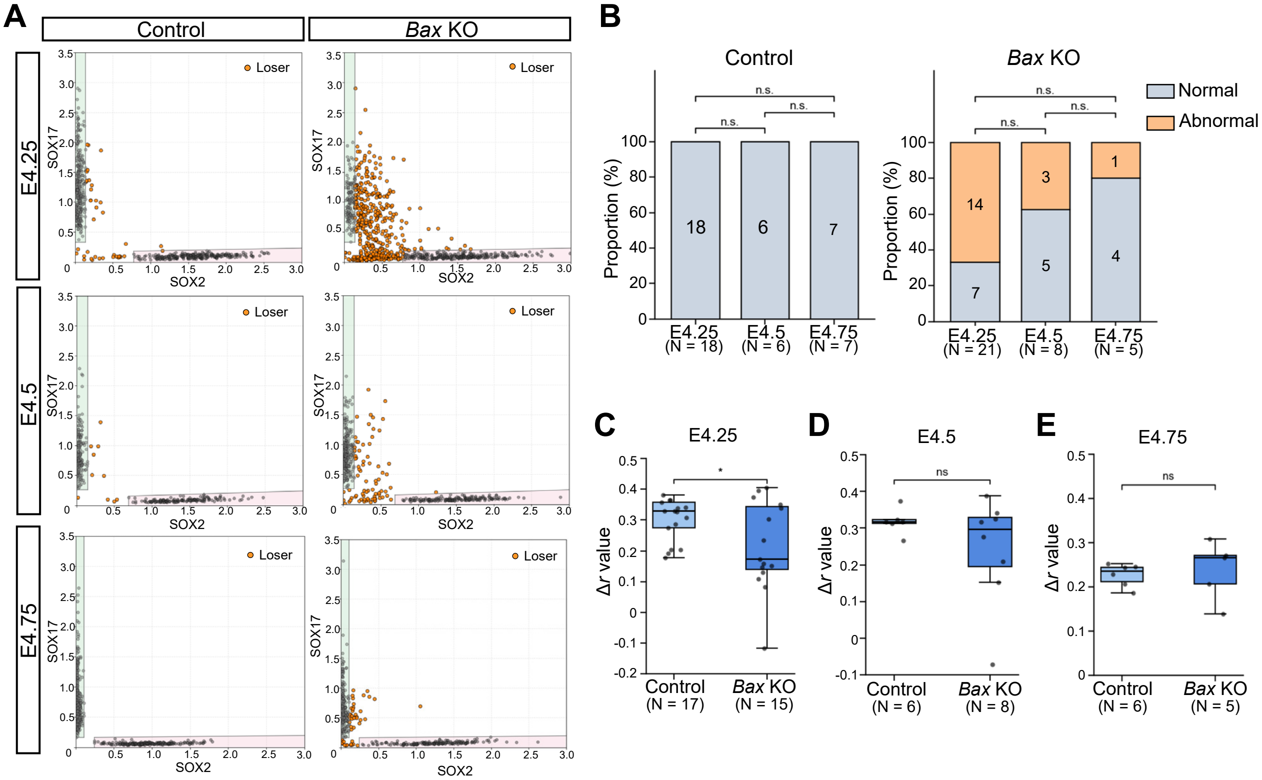



**Figure S2. Loser cells are largely eliminated from the epiblast during the peri-implantation stage, related to Figure 2**

(A) Quantification of SOX2 and SOX17 fluorescence intensities shown in Fig. 2C. Each dot represents an individual cell.

(B) Proportion of embryos exhibiting defects in epiblast–PrE cell sorting in control and *Bax* KO embryos during peri-implantation stages. Numbers within each segment indicate the number of embryos in each category. n.s., not significant (Pairwise Fisher's exact test with Holm correction).

(C–E) Quantification of $\Delta r$, representing the difference in relative distance between epiblast and PrE cells, at E4.25 (C), E4.5 (D), and E4.75 (E). $*p < 0.05$; n.s., not significant (two-tailed unpaired Welch’s *t*-test).

### Figure S3

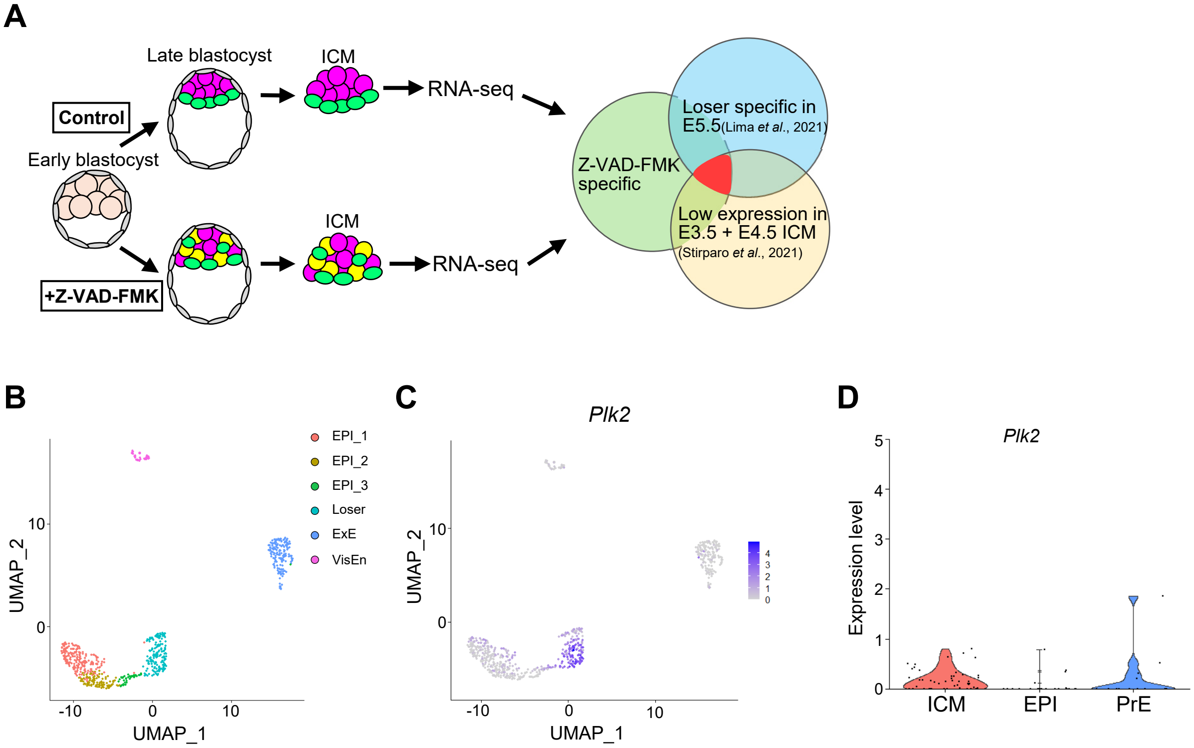


**Figure S3. Expression of loser-specific genes, related to Figure 4**

(A) Schematic of experimental design.

(B) UMAP plot of the scRNA-seq data of E5.5 mouse embryos cultured for 16 h with or without a caspase inhibitor, Z-VAD-FMK (accession number E-MTAB-80-640).[3] The clusters EPI_1/EPI_2 and EPI_3 likely correspond to the Normal (winner) epiblast and Intermediate clusters, respectively.

(C) UMAP plot showing expression of *Plk2* in E5.5 mouse embryos.

(D) Violin plot showing expression levels of *Plk2* in E3.5 ICM and E4.5 epiblast (EPI) and PrE.[1]

### Figure S4

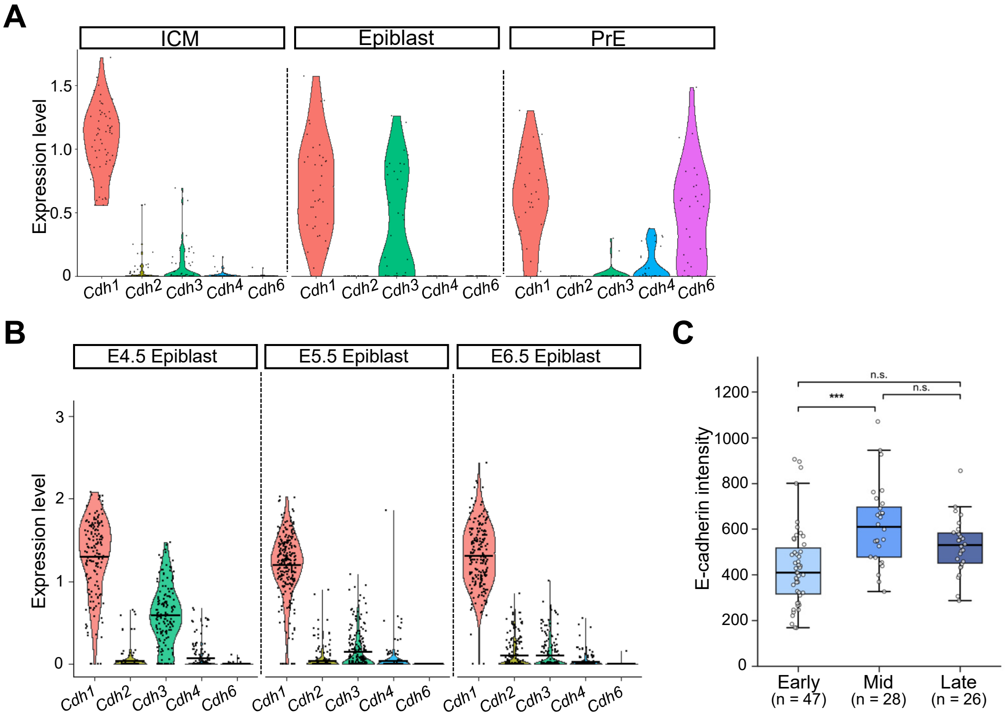



**Figure S4. Expression of cadherins in normal embryos, related to Figure 5**

(A) Expression levels of cadherin genes in E3.5 and E4.5 embryos.[1]

(B) Expression levels of cadherin genes in E4.5, E5.5, and E6.5 epiblast.[2] Horizontal lines indicate mean values.

(C) Quantification of E-cadherin fluorescence intensity at cell–cell junctions in the ICM/epiblast at early, mid, and late blastocyst stages shown in Figure 5A–5C. ***$p < 0.001$; n.s., not significant (one-way ANOVA followed by Tukey’s multiple-comparison test).

### Figure S5

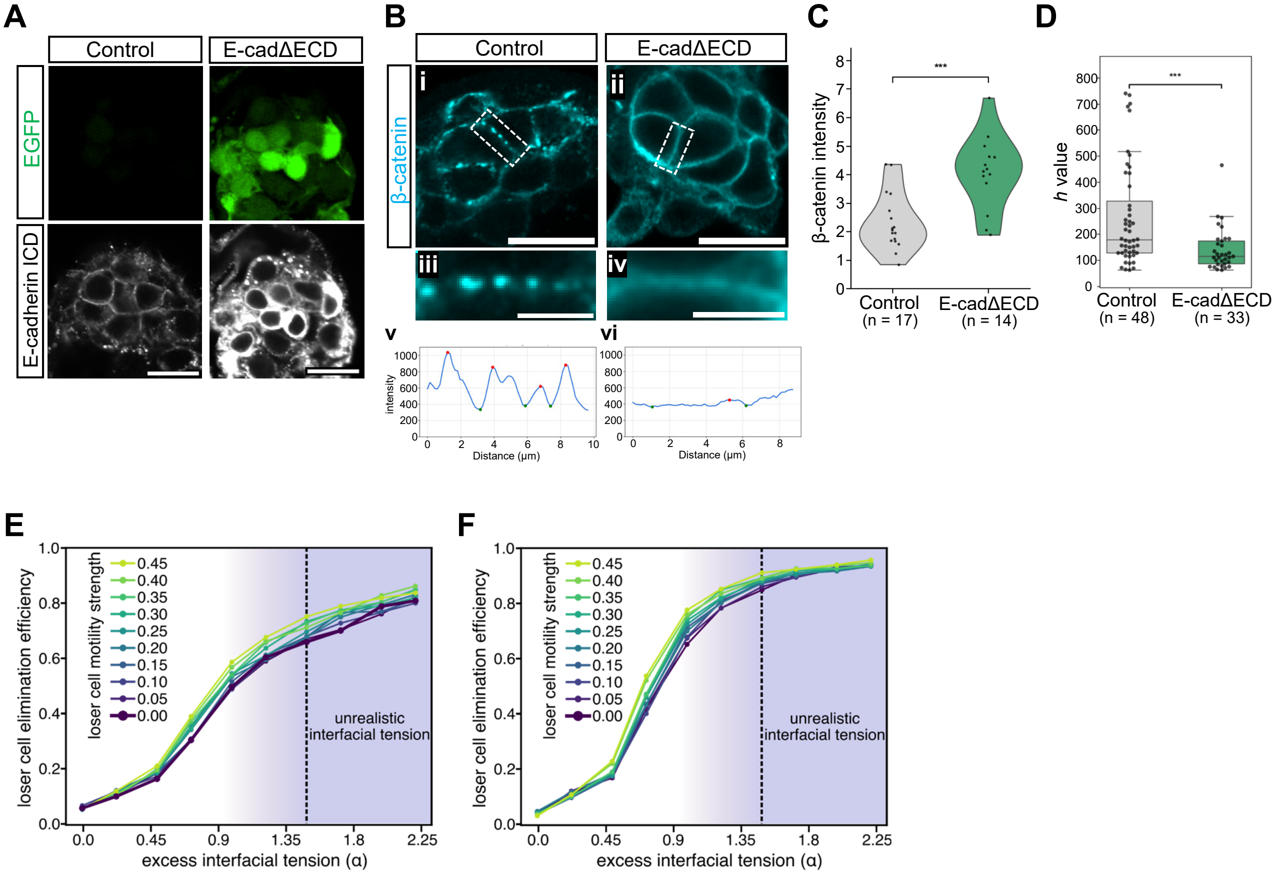


**Figure S5. Reduced E-cadherin-mediated cell–cell adhesion promotes cell sorting, related to Figure 6**

(A) Representative images of control and E-cadΔECD embryos at the late blastocyst stage, stained for intracellular domain (ICD) of E-cadherin (white). Scale bars, 20 μm.

(B) (i, ii) Representative images of control (i) and E-cadΔECD (ii) embryos at the late blastocyst stage stained for $\beta$-catenin (cyan). Scale bars, 20μm. (iii, iv) Enlarged images of the junctions indicated by dashed lines in (i) and (ii), respectively. Scale bars, 5 μm. (v, vi) Representative line intensity profiles of $\beta$-catenin signals along the cell membranes shown in (iii) and (iv), respectively.

(C) Quantification of $\beta$-catenin fluorescence intensity shown in (B). ***$p < 0.001$ (two-tailed unpaired Welch’s *t*-test).

(D) Quantification of h values shown in (B-v, B-vi). ***$p < 0.001$ (two-tailed unpaired Welch’s *t*-test).

(E, F) Loser cell motility has a small effect on loser cell elimination efficiency in the *Bax* KO computational model. Zero loser cell motility is shown in bold. The dashed vertical line is the boundary at which loser-epiblast interfacial tension becomes unrealistic. Each data point is an average of 1,000 replicate simulations. As loser-epiblast interfacial tension increases, so does loser interfacial tension with other cells (controlled by parameter α, see Text S1). (E) shows elimination efficiencies when the loser and epiblast cell perimeter lengths (fluidity) are equal. (F) shows elimination efficiencies when loser cell perimeter length is increased by 9% for all data points.
