## Supplementary material for "Cell sorting provides a second layer of quality control during epiblast formation": Text S1

**Supplemental text**

**Text S1. Supplementary Methods for the Bax KO embryo model**

**Text S1. Supplementary Methods for the Bax KO embryo model**

**S1. CPM Hamiltonian and Update Algorithm**

The total embryo energy in our model is described by the following Hamiltonian, H, given by:

$$H=\sum_{i,i'} \left[ B-J\left( \tau\left( i \right),\tau\left( i' \right) \right) \right]\left[ 1-\delta\left( \sigma_{i},\sigma_{i'} \right) \right]+\sum_{\sigma>0} \frac{E}{P_{\sigma}}\left( p_{\sigma}-P_{\sigma} \right)^{2}+\sum_{\sigma>0} \frac{K}{V_{\sigma}}\left( \upsilon_{\sigma}-V_{\sigma} \right)^{2} \left( 1 \right)$$

where *i* indexes all lattice pixels, *i'* indexes neighbors within a radius √*N* of pixel *i*, and *σ* indexes individual cells (*σ* = 0 denotes the blastocoel medium). The first term on the right-hand side determines the interfacial energy between cells, where *B* is a baseline contact energy, *J*(*τ*(*i*), *τ*(*i'*)) ≡ *J_ττ'_* is the reduction in contact energy due to affinity between cell types *τ*(*i*) and *τ*(*i'*), and *δ*(*σ_i_*, *σ_i'_*) is the Kronecker delta, restricting energy contributions to cell boundaries. The second and third terms on the right-hand side constrain each cell's current perimeter *p_σ_* and area *υ_σ_* to target values *P_σ_* and *V_σ_*, with elastic modulus *E* = 15 and bulk modulus *K* = 15, respectively. When active cell motility is included, an additional energy bias Δ*H*_mot_ (Section S7) is added to the energy change Δ*H* of each trial pixel copy.

To minimize lattice discretization artifacts, contact energy sums are computed over a neighborhood of order *N* = 5 (radius √5, comprising 20 neighboring pixels). Cell perimeters *p_σ_* are evaluated using the same √5 neighborhood and rescaled to Euclidean perimeter units following [1].

Pixel copies are executed using the fragmentation-free Metropolis algorithm of Durand and Guesnet [2], which at each step: (i) selects a random lattice pixel *i*, (ii) selects a random neighbor *i'* from its von Neumann neighborhood, and (iii) attempts to copy the state *σ_i'_* into site *i* provided connectivity of cell *σ_i_* is preserved, accepting the move with probability min(1, exp(−Δ*H*/*𝒯*)) with *𝒯* = 1. To keep the trophectoderm (TE) static (implementation described in S4), any copy attempt in which either *i* or *i'* belongs to TE is rejected. Although the TE cannot be copied or copied into, TE pixels still contribute to interfacial energies through the √5 interaction neighborhood.

Time in the CPM is measured in Monte Carlo steps (MCS), where 1 MCS corresponds to a number of pixel-copy attempts equal to the total number of lattice sites. To calibrate MCS to real developmental time, we benchmarked the timescale of epiblast-PrE segregation, which occurs over a known window from E3.75 to E4.25 (0.5 embryonic days). Incorporating experimentally measured shape indices and cell-cell affinities for epiblast and PrE cells from Yanagida et al. [3] (detailed in the following sections) to capture realistic sorting dynamics, we found that epiblast-PrE segregation completes in approximately 40,000 MCS. We therefore map 40,000 MCS to the E3.75–E4.25 window (corresponding to 80,000 MCS across the simulated E3.75–E4.75 period).

**S2. Adhesion and Perimeter Parameterization**

We tuned the target perimeter of cells in order to achieve a baseline shape index of approximately 3.95 as measured by Yanagida et al. [3]. The shape index is calculated by $S=p_{0}/\sqrt{\upsilon_{\sigma}}$, where *p_σ_* and *υ_σ_* are defined in Eq. (1). To achieve *S* ≈ 3.95, we constrained *P_σ_* = 80 for all *σ* (in rescaled Euclidean units). However, *P_σ_* is changed temporally in PrE and loser cells to increase cell fluidity (described in S6), and also decreases with cell size upon cell division (described in S5). With *P_σ_* = 8, epiblast, loser and PrE cells have a mean shape index of *S* ≈ 3.95 in our simulations. The shape index of cells is also affected by contact energies, which were tuned alongside *P_σ_* to achieve this *S* ≈ 3.95.

We now describe contact energies in our model. In Eq. (1), the baseline contact energy is *B* = 2.40, and the total contact energy for two interacting entities is *I_ττ'_* = *B* − *J_ττ'_*. We make the following assumptions to determine the affinities *J_ττ'_* at the end of simulations (E4.75) in our model:

- PrE cells downregulate adhesion proteins like E-cadherin, leading to slightly weaker affinity with other cells compared to epiblast cells. We use affinities similar to those used in Yanagida et al. [3].
- Epiblast cells have higher affinity for the polar TE than PrE due to their higher E-cadherin expression.
- The affinity for all cells to the blastocoel is equal.
- No E-cadherin maturation in loser cells causes a reduction in affinity to the TE, PrE, other loser cells, and epiblast cells (relative to epiblast cells). However, the quantity of this reduction is unknown.

We implement these assumptions in the symmetric affinity matrix *J_ττ'_* (*J_ττ'_* = *J_τ'τ_*), as follows:

|  | Epiblast | PrE | Loser | Polar TE | Mural TE | Blastocoel |
| --- | --- | --- | --- | --- | --- | --- |
| Epiblast | 1.60 | 1.20 | *x* | 1.20 | 0.30 | 1.10 |
| PrE |  | 0.80 | 0.65*x* + 0.16 | −0.40 | 0.50 | 1.10 |
| Loser |  |  | 2.0*x* − 1.60 | 1.2*x* − 0.72 | 0.3*x* − 0.18 | 1.10 |
| Polar TE |  |  |  | — | — | 1.10 |
| Mural TE |  |  |  |  | — | 1.10 |
| Blastocoel |  |  |  |  |  | — |

Here, *x* parameterizes the affinity between loser and epiblast cells, *x* ∈ [0.60, 1.60], which is the main variable in our simulations as it is not experimentally known. At *x* = 1.60, all loser-epiblast, loser-PrE, loser-loser, and loser-TE affinities match those of epiblast cells. A decrease in *x*, corresponding to reduced affinity between loser cells and other cells, causes cell-cell and cell-TE affinities involving loser cells to decrease monotonically together, raising *I*_Loser,_*_τ_* for all *τ* (i.e., loser cells have lower affinity for other cells). The lower bound *x* = 0.60 was chosen because it is just beyond the point at which loser cells detach from each other entirely (*x* = 0.70; Section S3).

To report the effect of changing *x* intuitively in the main text, we map *x* onto the dimensionless interfacial tension parameter *α*, defined as the increase in loser-epiblast contact energy relative to the PrE-epiblast contact energy:

$$\alpha\left( x \right)=\frac{I_{\text{EPI,Loser}}\left( x \right)-I_{\text{EPI,EPI}}}{I_{\text{EPI,PrE}}-I_{\text{EPI,EPI}}}=4.00-2.5x. (2)$$

When *α* = 0 (*x* = 1.60), loser cells have epiblast-like contact energies to all other cells. When *α* = 1 (*x* = 1.20), loser cells have the same contact energies relative to epiblast as exhibited by PrE. Our 10-point sweep shown in the main text spans *α* ∈ [0, 2.25].

**S3. Calibration of Realistic Interfacial Tensions**

To determine what values of *α* are physiologically realistic, we evaluated both (1) the physical cohesion limit of loser cells, and (2) the cell-cell affinity asymmetry ratio *β* measured experimentally in mouse ICM cell doublets [3, 4].

Loser cell detachment limit. When *α* is sufficiently high, loser cells will spontaneously detach from each other when surrounded by a blastocoel medium. We assume that an *α* value above that which is required for spontaneous detachment is unrealistic because loser cells still express E-cadherin. The value of *α* at which spontaneous detachment occurs is determined by the inequality *γ*_Loser,_*_M_*(*α*) = *I*_Loser,_*_M_* − (*I*_Loser,Loser_ + *I_M_*_,_*_M_*)/2 < 0, where *M* is the blastocoel and *γ*_Loser,_*_M_* is the effective interfacial tension (more generally calculated by *γ_C_*_1,_*_C_*_2_ = *I_C_*_1,_*_C_*_2_ − (*I_C_*_1,_*_C_*_1_ + *I_C_*_2,_*_C_*_2_)/2, where *C*_1_ and *C*_2_ are distinct types). Plugging in the values from the affinity matrix gives *γ*_Loser,_*_M_* = 0.90 − 0.40*α*, which is less than zero when *α* > 2.25. We thus chose our parameter sweeps to stop at *α* = 2.25.

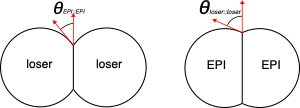
Relating CPM energies to doublet affinity ratios. To benchmark differential interfacial tensions against experimental data, we used the homotypic cell-doublet affinity ratio *β* introduced by Yanagida et al. [3]. In these experiments, isolated doublets of two identical cells of type *C* surrounded by medium form an external contact angle *θ_C_*_::_*_C_* (Fig. 1), and the affinity asymmetry between two cell types *C*_1_ and *C*_2_ is quantified by:

Figure 1. Illustration of homotypic cell doublet experiments performed in Yanagida et al. (2022). The result of the cell doublet experiments is the exterior half-angle measured at the triple point at the vertex where cells meet, $\theta_{C_{1}\text{::}C_{1}}$, where $C_{1}$ is the cell type. On the left, we show an example of a small $\theta_{\text{Loser::Loser}}$ caused by weak E-cadherin binding. On the right, we show an example of high $\theta_{EPI\text{::}EPI}$caused by strong E-cadherin binding.

$$\beta_{C_{1}/C_{2}}=\frac{\cos\left( \theta_{C_{1}\text{::}C_{1}} \right)}{\cos\left( \theta_{C_{2}\text{::}C_{2}} \right)} \left( 3 \right)$$

A value of *β_C_*_1/_*_C_*_2_ < 1 indicates that *C*_1_ cells adhere more strongly to one another than *C*_2_ cells do, biasing *C*_2_ toward the exterior of a mixed aggregate.

Experimental measurements across sorting embryonic tissues establish a realistic physiological range for *β*. In the mouse ICM, Yanagida et al. [3] measured *β*_EPI/PrE_ = 0.79 ± 0.04 between epiblast and PrE cells, demonstrating that epiblast-PrE sorting involves only a small affinity asymmetry because it is assisted by active surface fluctuations. At the other extreme, Maître et al. [4] measured steady-state homotypic contact angles of ~70° for ectoderm and ~40° for mesoderm/endoderm in gastrulating zebrafish embryos, corresponding to *β*_ECTO/ENDO_ = cos(70°)/cos(40°) ≈ 0.44. However, zebrafish germ layers are distinct lineages that undergo large-scale cortical tension remodeling and actomyosin-driven separation [4]. Epiblast and loser cell lineages diverge over less than a day (E3.75–E4.50), which our experiments show is through differences in E-cadherin maturation and adhesion. Thus, although loser cell adhesion to other ICM cells is likely less than the epiblast-PrE differential (*β* ≈ 0.80), we assume it is unlikely to exceed the asymmetry separating distinct germ layers. We therefore take *β* ≈ 0.80 as an approximate upper bound and *β* ≈ 0.40 as an approximate lower bound for physiologically realistic sorting.

To identify the value of *α* at which *β*_EPI/Loser_ reaches this 0.40 lower bound, we treat the blastocoel as the surrounding medium *M* and evaluate equilibrium doublet angles assuming cell perimeter constraints are satisfied (*p_σ_* ≈ *P_σ_*, since non-zero perimeter strain can slightly shift *β_C_*_1/_*_C_*_2_). By the Young–Dupré force balance, the contact angle satisfies cos(*θ_C_*_::_*_C_*) = min(1, *I_C,C_*/2*I_C,M_*), where *I_C,C_* and *I_C,M_* are the cell–cell and cell–blastocoel contact energies from Section S2. Because epiblast, PrE, and loser cells share the same blastocoel energy (*I_C,M_* = 1.30), the denominator cancels whenever doublets remain adhered (*I_C,C_* ≤ 2*I_C,M_* = 2.60), reducing the formula for *β* to $\beta_{C_{1}/C_{2}}=I_{C_{1},C_{2}}I_{C_{1}{,C}_{2}}$. Substituting *I*_EPI,EPI_ = 0.80, *I*_PrE,PrE_ = 1.60, and *I*_Loser,Loser_(*α*) = 0.80(1 + *α*) yields:

$$\beta_{\text{EPI/Loser}}\left( \alpha\right)=\frac{1}{1+\alpha},\quad\quad\beta_{\text{PrE/Loser}}\left( \alpha\right)=\frac{2}{1+\alpha} \left( 4 \right)$$

while loser doublets remain cohesive. Tracing these ratios as *α* increases reveals three regimes:

- For *α* < 1.00, *β*_PrE/Loser_ > 1, meaning loser cells remain more cohesive than PrE cells and experience a weaker outward sorting bias than PrE.
- At *α* = 1.00, loser and PrE cells have equal homotypic cohesion (*β*_PrE/Loser_ = 1.00, while *β*_EPI/Loser_ = 0.50).
- At *α* = 1.50, *β*_PrE/Loser_ = 0.80 (matching the mild mouse ICM differential measured by Yanagida et al. [3]) while *β*_EPI/Loser_ = 0.40, reaching the lower bound for realistic affinity asymmetry.

We therefore take *α* = 1.50 as the upper boundary for physiologically realistic interfacial tension. Beyond this boundary, pushing *α* past *α* = 2.25 causes *I*_Loser,Loser_ to exceed 2*I_CM_* = 2.60, at which point *θ*_Loser::Loser_ reaches 0° and two loser cells completely detach from one another in the blastocoel medium; we accordingly terminated our parameter sweep at *α* = 2.25 so that it terminates at complete detachment.

**S4. Initial Geometry and Trophectoderm Boundary**

Simulations start at E3.75 with 7 ICM cells (4 epiblast, 2 PrE, 1 loser), consistent with an approximate 2D cross-section (*n* ≈ *N*^2/3^ ≈ 7.4) of a ~20-cell 3D ICM. Initial cell centers are arranged on a polar cap of the trophoblast-enclosed cavity and Voronoi-tessellated. Each cell starts with an initial target area *V_σ_* = 400 pixels and target perimeter *P_σ_* = 80 pixels. The TE is initialized as a static circular annulus (radius of 40 pixels, thickness of 4 pixels). TE sites within direct proximity of the initial ICM are designated as polar TE, with the remainder designated as mural TE. Every 5,000 MCS (~0.06 days), the TE annulus expands slightly while conserving polar TE area to mimic blastocyst expansion. Before ICM cells differentiate into epiblast, PrE and loser, the simulation undergoes a brief equilibration period where all cells have a uniform baseline adhesion so that cells relax from the initial Voronoi polygonization.

**S5. Cell Division and Perimeter Rescaling**

Starting from the initial 7 cells, every cell undergoes two rounds of stochastic division. After lineage specification, the first division time *t*_1_ for each cell is drawn uniformly from [*t*_0_, *t*_0_ + *T*_div_/2], where *t*_0_ = 1,000 marks the end of the equilibration window and *T*_div_ is the mean cell-cycle duration, which we chose as 0.45 days. Upon division, each daughter cell is assigned an independent second division time *t*_2_ drawn from a normal distribution with mean and variance: *𝒩*(*t*_1_ + *T*_div_, (*T*_div_/12)²). Daughter cells inherit the parent's lineage identity (epiblast, PrE, or loser).

At each division, the target area *V_σ_* is halved (400 → 200 → 100 pixels), and the target perimeter is updated according to:

$$P_{\sigma}=82\sqrt{\frac{V_{\sigma}}{400}}-\epsilon(5)$$

where *ε* = 2 is an empirical correction accounting for discrete lattice perimeter effects at smaller cell areas. We tuned *ε* so that the cell shape indices remain approximately equal when cells get smaller upon division (cell shape indices are described in S2).

**S6. Temporal Regulation of Fluidity and Adhesion**

In this section, we describe how cell fluidity and adhesion of both PrE and loser cells is temporally regulated in our model. As per Yanagida et al. [3], sorting of the epiblast and PrE during E3.75 to E4.25 occurs through a combination of active cell-surface fluctuations and differential adhesion. Since active cell-surface fluctuations were shown to have a similar effect to increasing cell fluidity, we chose to increase cell fluidity of PrE cells to model these fluctuations. PrE cell fluidity is regulated via a piecewise-linear temporal schedule. From E3.75–E4.0, the target perimeter of PrE cells is elevated above Eq. (5) by a factor of 1.15, yielding an average cell shape index of ≈ 4.4 (compared to ≈ 3.95 for epiblast cells). From E4.0 to E4.25, this perimeter elevation ramps linearly down to 0%, restoring PrE cells to a baseline shape index of ≈ 3.95. This schedule reflects the completion of PrE-epiblast sorting at approximately E4.25.

Prior to E4.20, we assume that loser cells behave identically to epiblast cells. Over a transition window from E4.20–E4.40, a linear ramp *f*_Loser_(*t*) ∈ [0, 1] drives three changes:

- Interfacial affinities for loser cells interpolate linearly as (1 − *f*_Loser_)*J*_epiblast,_*_τ_* + *f*_Loser_*J*_Loser,_*_τ_*. Note that while biologically this divergence reflects E-cadherin maturation in the epiblast relative to loser cells, in the model it is implemented equivalently as a reduction in loser contact energies relative to fixed epiblast values. The interfacial affinities for loser cells with PrE also go down due to assumed maturation of binding between PrE cells.
- When testing increased loser fluidity, the loser target perimeter increases linearly by *f*_Loser_(*t*) Δ*P*_Loser_. We increase Δ*P*_Loser_ as a proportion of $P_{\sigma}$, with these proportions shown in the graph in the main text.
- When testing active loser motility, the loser motility strength ramps linearly with *f*_Loser_(*t*) (described in Section S7).

**S7. Active Cell Motility**

Active cell motility is implemented as a persistent random walk coupled to each cell's recent center-of-mass (COM) displacement. Put simply, each cell moves in the direction of its running-average velocity, ${\bar{\mathbf{v}}}_{\sigma}\left( t \right)$, over a persistence window of $\tau_{p}=40$ MCS. To determine ${\bar{\mathbf{v}}}_{\sigma}\left( t \right)$, we first compute the instantaneous COM velocity, $\mathbf{v}_{\sigma}\left( t \right)$, at each MCS by $\mathbf{v}_{\sigma}\left( t \right)=\mathbf{X}_{\text{COM},\sigma}\left( t \right)-\mathbf{X}_{\text{COM},\sigma}\left( t-1 \right)$, where $\mathbf{X}_{\text{COM},\sigma}\left( t \right)$ is the cell COM at time *t*. We then average v*_σ_*(*t*) over the persistence window *τ_p_* to obtain v̄*_σ_*(*t*). For each trial pixel copy (evaluated at fixed v̄*_σ_*(*t*)), an active motility bias Δ*H*_mot_ is added to the total Hamiltonian energy change Δ*H* from Eq. (1):

$$\Delta H_{\text{mot}}=-\sum_{\sigma>0} \mu_{\sigma}\left( t \right)\left( \Delta\mathbf{X}_{\text{COM},\sigma}\cdot{\hat{\bar{\mathbf{v}}}}_{\sigma}\left( t \right) \right) \left( 6 \right)$$

where ΔX_COM,_*_σ_* is the change in the center of mass of cell *σ* resulting from the proposed pixel copy, *μ_σ_*(*t*) is the motility strength, and v̂̄*_σ_*(*t*) is the unit direction of persistent motion, defined as

$${\hat{\bar{\mathbf{v}}}}_{\sigma}\left( t \right)=\left\{ \begin{matrix} \frac{{\bar{\mathbf{v}}}_{\sigma}\left( t \right)}{\left| {\bar{\mathbf{v}}}_{\sigma}\left( t \right) \right|}, & \left| {\bar{\mathbf{v}}}_{\sigma}\left( t \right) \right|>0, \\ \mathbf{0}, & \left| {\bar{\mathbf{v}}}_{\sigma}\left( t \right) \right|=0. \end{matrix} \right. \left( 7 \right)$$

The motility strength *μ_σ_*(*t*) scales inversely with the square root of the cell target area:

$$\mu_{\sigma}\left( t \right)=f_{\text{Loser}}\left( t \right) \mu_{0}\sqrt{\frac{V_{\text{init}}}{V_{\sigma}}} \left( 8 \right)$$

where *μ*_0_ is the constant baseline motility parameter swept for loser cells (defined at *V*_init_ = 400), *f*_Loser_(*t*) is the temporal ramp defined in Section S6, and *μ_σ_*(*t*) = 0 for epiblast and PrE cells.
