## Supplementary material for "Cell sorting provides a second layer of quality control during epiblast formation": list of supplemental materials

***Supplemental Figures***

**Figures S1-S5**

***Spread sheets***

**Table S1**

**List of genes identified by RNA-seq as selectively expressed in ICMs of Z-VAD-FMK-treated embryos**

**Table S2**

**List of genes selectively expressed in loser cells of E5.5 embryos**

***Supplemental Text***

**Text S1**

**Supplementary Methods for the Bax KO embryo model**

***Supplemental Movies***

**Movie S1**

**Time-lapse movie of a *DsRed* ⬄ *Yap1;Bax* dKO embryos, showing the migration of an unlabeled loser cell toward the blastocoel.**

**Movie S2**

**Time-lapse movie of a *Plk2^CreERT2^;R26RR;Bax* KO embryo, showing the migration of a labeled loser cell into the ExE.**

**Movie S3**

**Time-lapse movie of a control ⬄ *EcadΔECD* embryo, showing the sorting out of EcadΔECD-expressing cells from the epiblast.**

**Movie S4**

**Simulation with differential interfacial tension between epiblast and loser cells, showing incomplete loser cell elimination.**

**Movie S5**

**Simulation with increased loser cell fluidity and differential interfacial tension between epiblast and loser cells, showing efficient loser cell elimination.**
